# De novo design and potentiation of anti-CRISPRs across the hypercompact Cas12f family

**DOI:** 10.64898/2026.12.17.774871

**Authors:** Do-Wook Kim, Chien-Hui Ma, Kaoling Guan, Morgan L. Handojo, Douglas H. Chang, Kaci L. Erwin, Hongshan Zhang, Paola Carneiro, David W. Taylor, Claus O. Wilke, Andrew D. Ellington, Ilya J. Finkelstein

## Abstract

Cas12f nucleases, the smallest class 2 effectors, are increasingly used where delivery payload is constrained, yet no Cas12f off-switch has been reported. Here we develop a workflow for *de novo* design and avidity-based improvement of synthetic anti-CRISPRs (SynAcrs). Using BindCraft, we generate binders against the dimerization interface of three Cas12f orthologs from distinct clades and screen them in a pooled bacterial assay, yielding SynAcrs against AsCas12f, RhCas12f, and epPsaCas12f. Each SynAcr blocks only its cognate nuclease. A cryo-EM structure places the binder at the dimerization interface, alanine scanning identifies key contacts, and mass photometry shows that the AsCas12f SynAcr traps the nuclease as an inactive monomer. We then fuse a second binder against an adjacent epitope, increasing avidity and improving inhibition up to 11-fold. This work establishes the assembly interface of an obligate oligomer as a designable target, and staged avidity engineering as a route to potent *de novo* inhibitors.

## Introduction

Class 2 CRISPR effectors are widely used for genome editing, transcriptome engineering, and diagnostics [1, 2]. Among these effectors, Cas12f nucleases are particularly promising because their small size (*∼*400–500 amino acids) enables packaging in adeno-associated virus (AAV) vectors for mammalian genome editing [3–5]. This compact architecture arises from obligate homodimerization, in which two Cas12f monomers assemble around a single guide RNA (sgRNA) to form a composite RuvC active site at the dimer interface [6, 7].

As CRISPR effectors advance toward clinical and synthetic biology applications, precise control over their activity becomes increasingly important. Beyond nucleic acid cleavage, these effectors are widely used to regulate transcription through programmable gene activation (CRISPRa) and repression (CRISPRi). Natural anti-CRISPR (Acr) proteins, encoded by phages and other mobile genetic elements, inhibit CRISPR effectors through diverse mechanisms, providing an independent layer of post-translational control without altering the effector or its sgRNA [8–11]. Because Acrs are small and genetically encoded, they can be delivered alongside their target effectors to control when and for how long those effectors are active. In genome editing, limiting this activity window can reduce off-target editing [10–13]. Acrs have also been used to control CRISPRa and CRISPRi in synthetic gene circuits [14], with additional applications in biosensing, phage engineering, and phage therapy against CRISPR-encoding pathogens [11, 15, 16]. However, natural Acr discovery has lagged behind effector discovery, with most studies focusing on Cas9 and Cas12a orthologs [9, 16]. To our knowledge, no natural or synthetic Acr has been reported to directly inhibit Cas12f.

Here, we develop potent synthetic anti-CRISPRs (SynAcrs) across the Cas12f family by targeting their obligate dimerization interfaces and potentiating initial hits through staged avidity engineering. Using a pooled bacterial plasmid-interference screen, we first isolate a monovalent SynAcr against AsCas12f that blocks DNA cleavage *in vitro* and suppresses genome editing by an engineered AsCas12f variant in human cells. Cryo-EM, mass photometry, and alanine-scanning mutagenesis show that this SynAcr engages the REC dimerization interface and traps AsCas12f as an inactive monomer. To further potentiate these inhibitors, we generate secondary binders against an adjacent, non-inhibitory REC epitope on the preformed AsCas12f–SynAcr complex. This approach yields bivalent SynAcrs that improve *in vitro* inhibition by up to 11-fold and restore near-complete protection under stringent bacterial selection. Applying the same pipeline to RhCas12f and to epPsaCas12f, for which no experimental structure exists, yields clade-specific SynAcrs. Together, these results deliver the first inhibitors for Cas12f nucleases, establish obligate assembly interfaces as designable control points for orthogonal regulation, and demonstrate staged avidity engineering as a general route to potent *de novo* inhibitors.

## Results

### *De novo* design of AsCas12f SynAcrs

Cas12f assembles around an sgRNA as an asymmetric homodimer required for substrate recognition and cleavage (**Fig. 1a**) [6, 7]. Dimerization relies on a symmetric interface between the two recognition (REC) lobes and a secondary asymmetric RuvC–RuvC interface; extending this interface correlates with higher cleavage efficiency across orthologs [17]. We therefore hypothesized that a *de novo*-designed SynAcr targeting the dimerization interface could disrupt Cas12f assembly and suppress its nuclease activity. In addition, we targeted surfaces that can block protospacer adjacent motif (PAM) recognition and sgRNA loading. These targets were inspired by the binding pockets of natural inhibitors of SpCas9 and other class 2 effector complexes [18–20].

**Figure 1:**
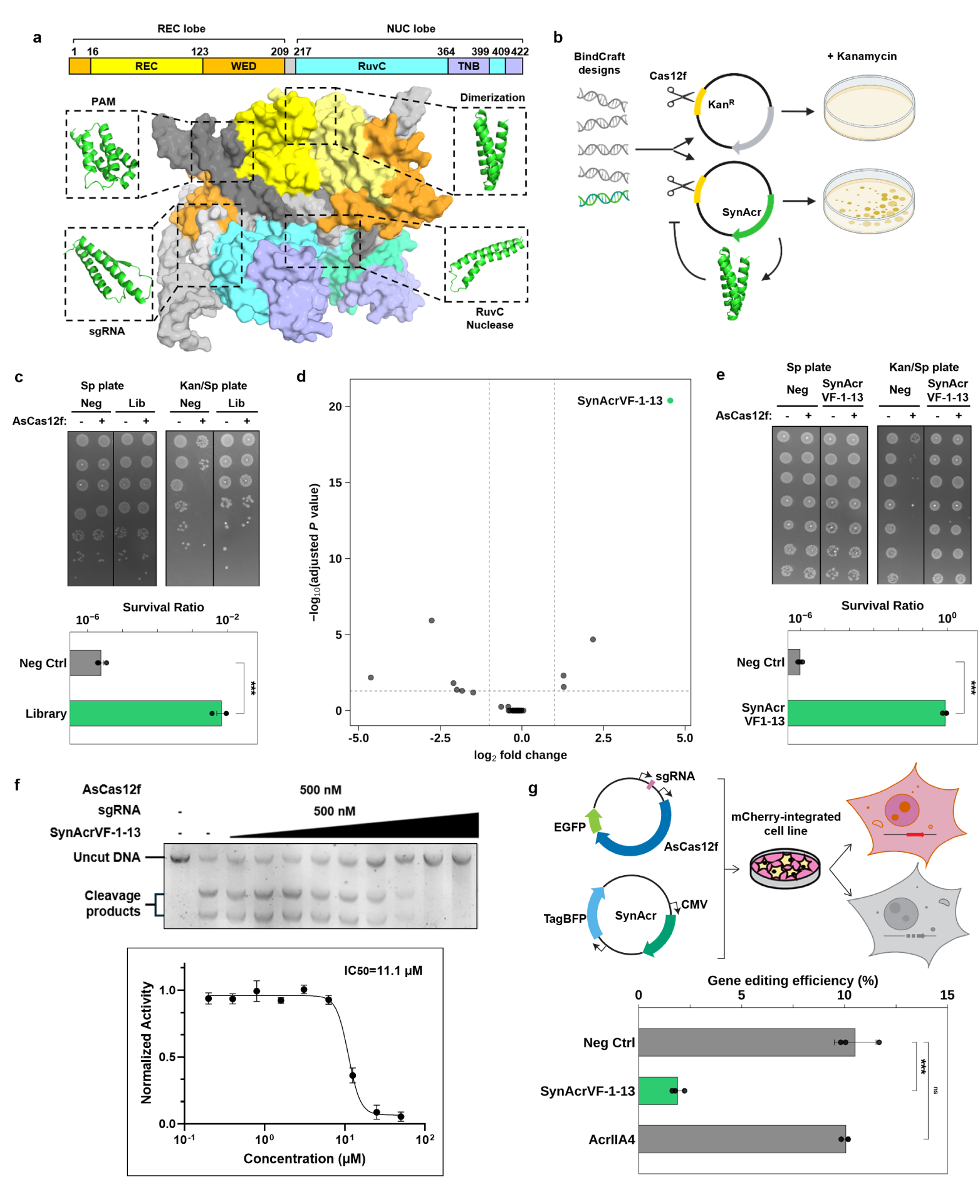
*De novo* design and pooled screening identify SynAcrVF-1-13, the first inhibitor of a Cas12f nuclease. (a) AsCas12f domain organization and homodimer structure (PDB 8J12). Green ribbons show BindCraft designs targeting the PAM- and sgRNA-interacting surfaces, REC–REC interface, and RuvC catalytic region. (b) Plasmid interference assay. An active SynAcr protects its encoding plasmid (pTarget) from AsCas12f cleavage, enabling growth on kanamycin. (c) Dilution plating and survival ratios (Kan/Sp CFU divided by Sp CFU) for the GFP control (Neg Ctrl) and 40-design pool (Library) with and without arabinose induction of AsCas12f. (d) Only SynAcrVF-1-13 (green) was significantly enriched upon AsCas12f induction (*n* = 3). (e) Individual validation of SynAcrVF-1-13 as in (c). (f) Dose-dependent inhibition of AsCas12f cleavage by SynAcrVF-1-13 *in vitro*. Points show means *±* s.e.m. Apparent IC_50_, 11.1 *±* 0.4 *µ*M (estimate *±* s.e.). (g) AsCas12f-HKRA editing in HEK293T cells (% mCherry-negative). Neg Ctrl, empty vector. Bars show means *±* s.d. Points show independent transfections (*n* = 3). In (c) and (e), bars show geometric mean survival ratios *±* s.e.m. Points represent independent colonies (*n* = 3). Comparisons with the respective negative control used two-tailed unpaired *t*-tests, with Welch’s correction in (c) and (e). \*\*\**P* < 0.001; ns, not significant.

We used BindCraft to design *de novo* SynAcrs against the dimerization domain and three other functionally essential surfaces of AsCas12f [21]. We chose BindCraft because it requires only a target structure and a set of hotspot residues, and its reported success rates yield candidate sets small enough to screen in a single pooled experiment [21]. In BindCraft, user-specified hotspot residues guide binder placement onto a chosen target surface. We specified four functional regions on AsCas12f: the dimerization interface (residues 40–90), the PAM-interacting surface (residues 65–70 and 179–185), the sgRNA-interacting surfaces (residues 143–149 and 352–360), and the RuvC catalytic region (D225 and E324) (**Fig. 1a** and **Supplementary Figure 1**). These four hotspots yielded 144 unique candidate designs that passed the computational filters: 121 targeting the dimerization interface, 3 targeting the PAM-interacting surface, 11 targeting the sgRNA-interacting surfaces, and 9 targeting RuvC (**Supplementary Figure 1**). We selected 40 candidates spanning all four target classes for synthesis and experimental evaluation. All 23 candidates targeting the PAM-interacting, sgRNA-interacting, or RuvC surfaces were included, while 17 of the 121 dimerization-interface candidates were prioritized on the basis of their interface predicted template modeling (ipTM) scores, which are a metric for confidence in a given predicted interface [22, 23].

We adapted a bacterial two-plasmid interference assay to screen for AsCas12f SynAcrs (**Fig. 1b**) [24, 25]. The first plasmid, pNuclease, expresses AsCas12f from an arabinose-inducible promoter and its cognate sgRNA from a constitutive promoter. The second, pTarget, carries a kanamycin-resistance gene, the protospacer that this sgRNA recognizes, and a candidate SynAcr under a doxycycline-inducible promoter. Because each candidate SynAcr protects the plasmid that encodes it, strong Cas12f inhibition keeps that candidate’s sequence in the surviving population. Inhibition is quantified by deep sequencing the pool of enriched pTargets after 6 h of Cas12f induction.

### A small-library screen yields a potent AsCas12f inhibitor

Screening the 40-design pooled library identified a single strong dimerization-interface hit, termed SynAcrVF-1-13 (**Fig. 1c–d**). Deep sequencing of the surviving pTarget pools showed that only SynAcrVF-1-13 was enriched upon AsCas12f induction (**Fig. 1d**). Individual validation by serial dilution plating confirmed that SynAcrVF-1-13 conferred nearly complete protection from AsCas12f plasmid interference (**Fig. 1e**). Recombinant SynAcrVF-1-13 also inhibited AsCas12f in a purified DNA cleavage assay (**Fig. 1f**). Preincubating SynAcrVF-1-13 with AsCas12f before adding sgRNA and a linear double-stranded DNA (dsDNA) substrate suppressed cleavage in a dose-dependent manner, with an apparent IC_50_ of 11.1 ± 0.4 µM.

### SynAcrVF-1-13 inhibits AsCas12f in mammalian cells

We next evaluated SynAcrVF-1-13 in human cells using a fluorescence-based *mCherry* disruption assay (**Fig. 1g**). In this system, a doxycycline-inducible *mCherry* reporter is integrated at the *AAVS1* safe-harbor locus of HEK293T cells via Bxb1 recombinase. Cells are co-transfected with two plasmids: pNuclease, which expresses an AsCas12f variant engineered for enhanced genome editing in mammalian cells (AsCas12f-HKRA) alongside an *mCherry*-targeting sgRNA, and pAcr, which expresses NLS-tagged SynAcrVF-1-13 from a CMV promoter [26]. Nuclease cleavage disrupts *mCherry* expression, whereas an active SynAcr preserves fluorescence. The percentage of mCherry-negative singlets decreased from 10.51 *±* 1.01% with the empty vector control to 1.88 *±* 0.31% with SynAcrVF-1-13, a 5.6-fold reduction (mean *±* s.d., *n* = 3 independent transfections per condition, *P* = 0.00015). The non-cognate control AcrIIA4, a well-characterized SpCas9 inhibitor, yielded 10.06 *±* 0.19% mCherry-negative singlets, which did not differ significantly from the empty vector control (*P* = 0.49). These results show that SynAcrVF-1-13 inhibits AsCas12f-HKRA-mediated editing in mammalian cells (**Fig. 1g**).

### SynAcrVF-1-13 traps AsCas12f as an inactive monomer

To probe the biochemical mechanism of inhibition, we expressed and purified AsCas12f and its cognate sgRNA [26]. We then mixed the nuclease and sgRNA with separately purified SynAcrVF-1-13 and assessed the oligomeric state of the resulting complexes by mass photometry. In the absence of SynAcrVF-1-13, approximately 58% of the detected particles were assigned to the dimeric state. Addition of SynAcrVF-1-13 shifted 95% of the detected particles to a monomeric state (**Fig. 2a**). This shift was consistent with previous mass photometry analyses showing that mutation of the AsCas12f dimerization interface similarly increases the monomeric population [17].

**Figure 2:**
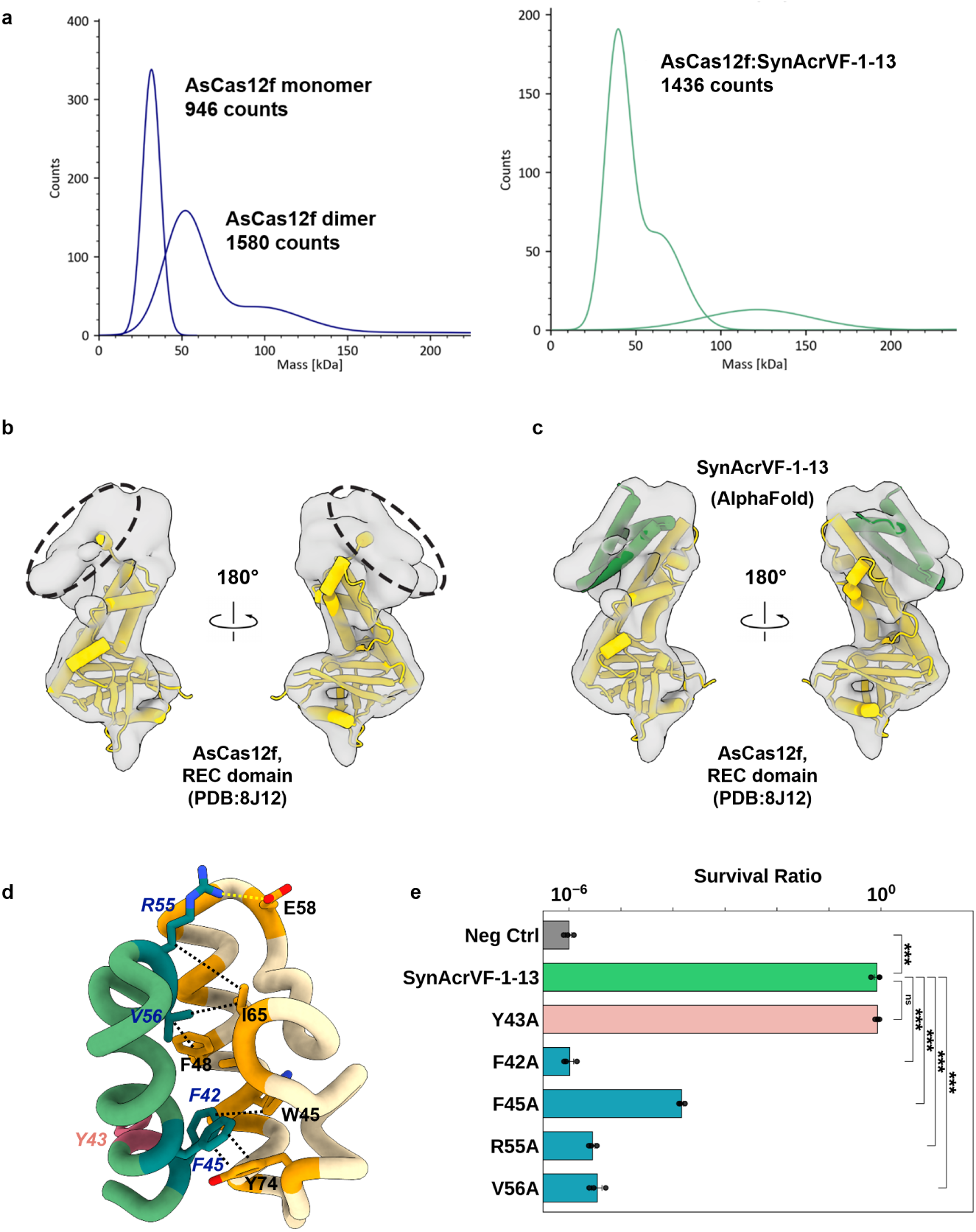
SynAcrVF-1-13 inhibits AsCas12f by disrupting the REC–REC dimerization interface. (a) Mass photometry of AsCas12f–sgRNA alone (blue) and after addition of SynAcrVF-1-13 (green). Each histogram shows particle counts from one of two independent acquisitions. (b) Cryo-EM map of the AsCas12f–SynAcrVF-1-13 complex with the AsCas12f REC domain fitted (PDB 8J12, yellow). Dashed outlines mark residual density in two views related by a 180° rotation. (c) Fitting the AlphaFold3 model into the same map places SynAcrVF-1-13 (green) in the residual density at the REC–REC dimerization interface. (d) Predicted interface between SynAcrVF-1-13 (green) and AsCas12f (orange). F42, F45, and V56 contact a hydrophobic cluster, and R55 forms a predicted salt bridge with E58. Y43 (salmon), on the same helix, serves as a non-contact control. (e) Survival ratios for SynAcrVF-1-13, single alanine variants at the five positions in (d), and the GFP negative control (pTarget-GFP) in the plasmid interference assay. Bars show geometric means *±* s.e.m. Points represent independent colonies (*n* = 3). \*\*\**P* < 0.001; ns, not significant.

Structural analysis by cryo-EM further supported the designed binding mode of SynAcrVF-1-13. AsCas12f and SynAcrVF-1-13 co-purified as a stable complex by size-exclusion chromatography, providing direct biochemical evidence for a stable interaction between the two proteins (**Supplementary Figure 2**). Cryo-EM analysis of this SEC-purified AsCas12f–SynAcrVF-1-13 complex yielded a structure corresponding to the REC domain of AsCas12f (**Supplementary Figure 3**), while leaving residual density adjacent to the REC domain that could not be accounted for by the AsCas12f structure alone (**Fig. 2b**). This residual density was comparable in volume to SynAcrVF-1-13. Fitting the AlphaFold3-predicted AsCas12f–SynAcrVF-1-13 complex into the cryo-EM structure positioned SynAcrVF-1-13 within this residual density at the predicted AsCas12f dimerization interface, in a binding mode closely matching the original computational design (**Fig. 2c**) [23]. We therefore used this structural model to guide alanine-scanning mutagenesis of the predicted interface.

Earlier structural work identified a hydrophobic cluster at the AsCas12f REC–REC dimerization interface comprising W45, F48, Y52, and I65 [26]. In the predicted complex, three SynAcrVF-1-13 residues engage this cluster: F42 with W45, R55 with Y52, and V56 with both F48 and I65. Two further contacts flank the core, a salt bridge from R55 to E58 and a contact from F45 to Y74 (**Fig. 2d**). We tested these predictions by mutating each contact residue to alanine and assaying the variants in the plasmid interference assay. As a negative control, we also mutated Y43, an aromatic residue on the same *α*-helix with no predicted contact. F42A, R55A, and V56A abolished inhibition, F45A caused a partial loss, and Y43A retained full activity (**Fig. 2e** and **Supplementary Figure 4**). Together, these results show that SynAcrVF-1-13 blocks AsCas12f dimerization via this epitope.

### Bivalent SynAcrs strongly inhibit Cas12f

*De novo* binders against oligomerization interfaces can modulate protein function in many systems [27, 28]. But an inhibitor at such an interface must compete with the second protomer for the same surface, which can limit its potency. We therefore reasoned that augmenting a SynAcr with a second binder that engages a distinct surface could improve its potency (**Fig. 3a**). To generate such binders, we ran a second design campaign with RFdiffusion3, which can condition on a predefined multichain complex and generate binders geometrically compatible with it [29, 30].

**Figure 3:**
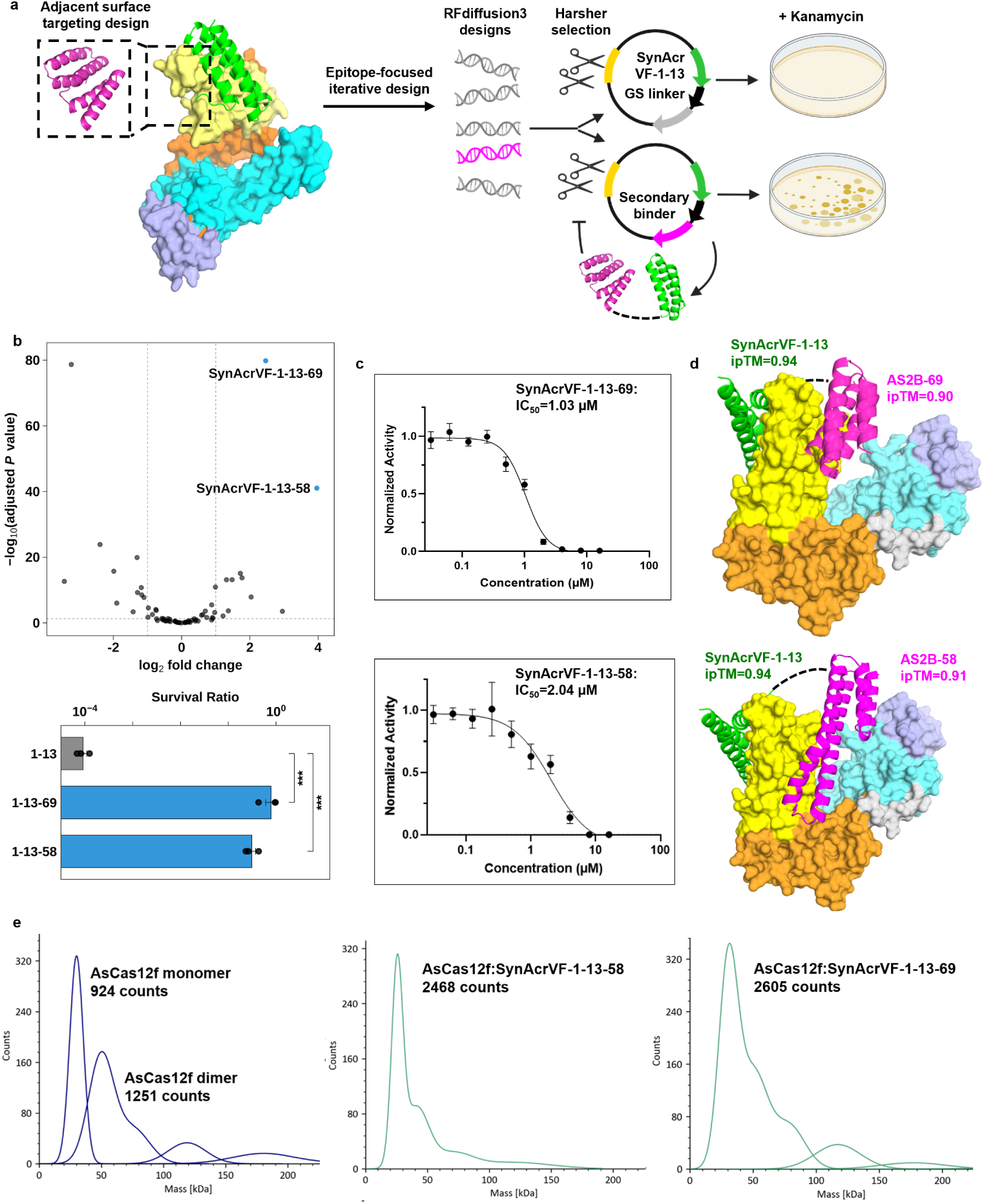
Fusing a second designed domain to SynAcrVF-1-13 improves inhibition of AsCas12f. (a) Bivalent SynAcr design. The AlphaFold3 model of AsCas12f bound to SynAcrVF-1-13 (green) shows the adjacent REC surface targeted for design (box) and a representative RFdiffusion3 binder (magenta). Secondary binders were fused to the C terminus of SynAcrVF-1-13 via a Gly–Ser linker and screened under conditions where SynAcrVF-1-13 alone no longer protected pTarget. (b) Pooled screening of 81 fusions identified SynAcrVF-1-13-58 and SynAcrVF-1-13-69 as the most enriched designs (volcano plot). Individual survival ratios are shown for both fusions and the monovalent parent (bar graph). Bars show geometric means *±* s.e.m. Points represent independent colonies (*n* = 3). \*\*\**P* < 0.001. (c) *In vitro* DNA cleavage dose–response curves for SynAcrVF-1-13-69 and SynAcrVF-1-13-58. Four-parameter fits yielded apparent IC_50_ values of 1.03 *±* 0.06 and 2.04 *±* 0.36 *µ*M, respectively. Each point is the mean of three independent reactions *±* s.e.m. Representative gels are shown in **Supplementary Figure 5.** (d) AlphaFold3 models place AS2B-69 and AS2B-58 (both magenta) on REC surfaces adjacent to the SynAcrVF-1-13 epitope (green). Per-binder ipTM scores are shown. (e) Mass photometry of AsCas12f–sgRNA alone or with SynAcrVF-1-13-58 or SynAcrVF-1-13-69. Each histogram shows particle counts from one of two independent acquisitions.

An AlphaFold3-predicted AsCas12f–SynAcrVF-1-13 complex was used as the structural template for secondary-binder design. We selected three solvent-exposed REC regions as hotspots—residues 44–49, 73–76, and 150–154—because each lies near the predicted SynAcrVF-1-13-binding site yet stays accessible to a second binding module. During backbone generation, AsCas12f and SynAcrVF-1-13 were retained as separate fixed chains, allowing RFdiffusion3 to generate secondary binders geometrically compatible with the preformed complex. A total of 12,000 secondary-binder backbones were generated, inverse-folded using ProteinMPNN, and evaluated by AlphaFold2 prediction in complex with the corresponding AsCas12f–SynAcrVF-1-13 target. Designs were filtered by requiring a sequence Shannon entropy greater than 3, no more than three consecutive identical residues, and an interface predicted aligned error below 10 Å. This process yielded 81 candidate secondary-binder sequences (labeled AS2B), including 15 directed against residues 44–49 and 66 directed against residues 73–76; no candidates targeting residues 150–154 passed the computational filters.

To select for higher-potency bivalent candidates, we made the bacterial assay more stringent. We expressed SynAcrs from a medium-copy p15A-origin plasmid and raised arabinose induction of AsCas12f to 0.8%. Under these conditions, SynAcrVF-1-13 alone supported a survival ratio of approximately 10*^−^*^4^. The 81 secondary-binder designs were fused to SynAcrVF-1-13 through a flexible Gly–Ser linker and screened under these stringent conditions (**Fig. 3b**). Deep sequencing of the surviving population identified SynAcrVF-1-13-58 and SynAcrVF-1-13-69 as the most strongly enriched fusion partners. Individual clones were subsequently validated in the plasmid interference assay (**Fig. 3b**). Both bivalent constructs restored survival to near the level observed in the absence of AsCas12f induction.

The activities of the augmented SynAcrs were improved in *in vitro* assays as well (**Supplementary Figure 5**). Monovalent SynAcrVF-1-13 displayed only modest potency, with an apparent IC_50_ of 11.1 ± 0.4 µM. Both bivalent SynAcrs were more potent: IC_50_ values of 2.04 ± 0.36 µM (SynAcrVF-1-13-58) and 1.03 ± 0.06 µM (SynAcrVF-1-13-69), approximately 5.4-fold and 10.8-fold improvements (**Fig. 3c**).

AlphaFold3 ternary complexes suggested that AS2B-58 and AS2B-69 each bind a REC surface adjacent to the AsCas12f dimerization interface and distinct from the epitope recognized by SynAcrVF-1-13. The pairwise ipTM score was 0.91 for AS2B-58 and 0.90 for AS2B-69 (**Fig. 3d** and **Supplementary Table 2**). The predicted binding geometries suggested that these secondary binders could reinforce SynAcrVF-1-13 engagement through bivalent binding to adjacent REC surfaces, but were unlikely to disrupt AsCas12f dimerization on their own (**Supplementary Figure 6**). Consistent with this prediction, AS2B-58 alone conferred no detectable plasmid protection. Although AS2B-69 alone increased survival significantly relative to the negative control, the survival ratio remained very low (approximately 10*^−^*^4^), indicating minimal protection (**Supplementary Figure 7**). Mass photometry further showed that the bivalent SynAcrs retained the ability to disrupt AsCas12f dimerization, shifting the AsCas12f ribonucleoprotein (RNP) population toward a predominantly monomeric state (**Fig. 3e**). Together, these results indicate that the secondary binders enhance SynAcr potency through avidity rather than independent inhibition, reinforcing blockade of AsCas12f dimerization.

### Generalizing SynAcr discovery to other Cas12f orthologs

We next extended our SynAcr design pipeline to phylogenetically divergent Cas12f orthologs (**Fig. 4a**). AsCas12f and RhCas12f occupy distinct Cas12f1 clades that recognize T-rich and C-rich PAMs, respectively, whereas epPsaCas12f, an evolved variant of *Pseudomonas aeruginosa* Cas12f (PsaCas12f), represents a third, phylogenetically distinct Cas12f2 clade [31–33]. SynAcrVF-1-13 showed no detectable inhibitory activity against either RhCas12f or epPsaCas12f (**Supplementary Figure 8**). The residues forming these dimerization interfaces are poorly conserved among the three proteins (**Fig. 4b**). We then sought to apply the dimerization interface-focused design strategy to RhCas12f and epPsaCas12f using ortholog-specific libraries. Notably, no experimentally determined structure was available for either PsaCas12f or its evolved variant epPsaCas12f. Thus, epPsaCas12f also provided an opportunity to determine whether functional SynAcrs could be designed using only a structure predicted directly from its protein sequence.

**Figure 4:**
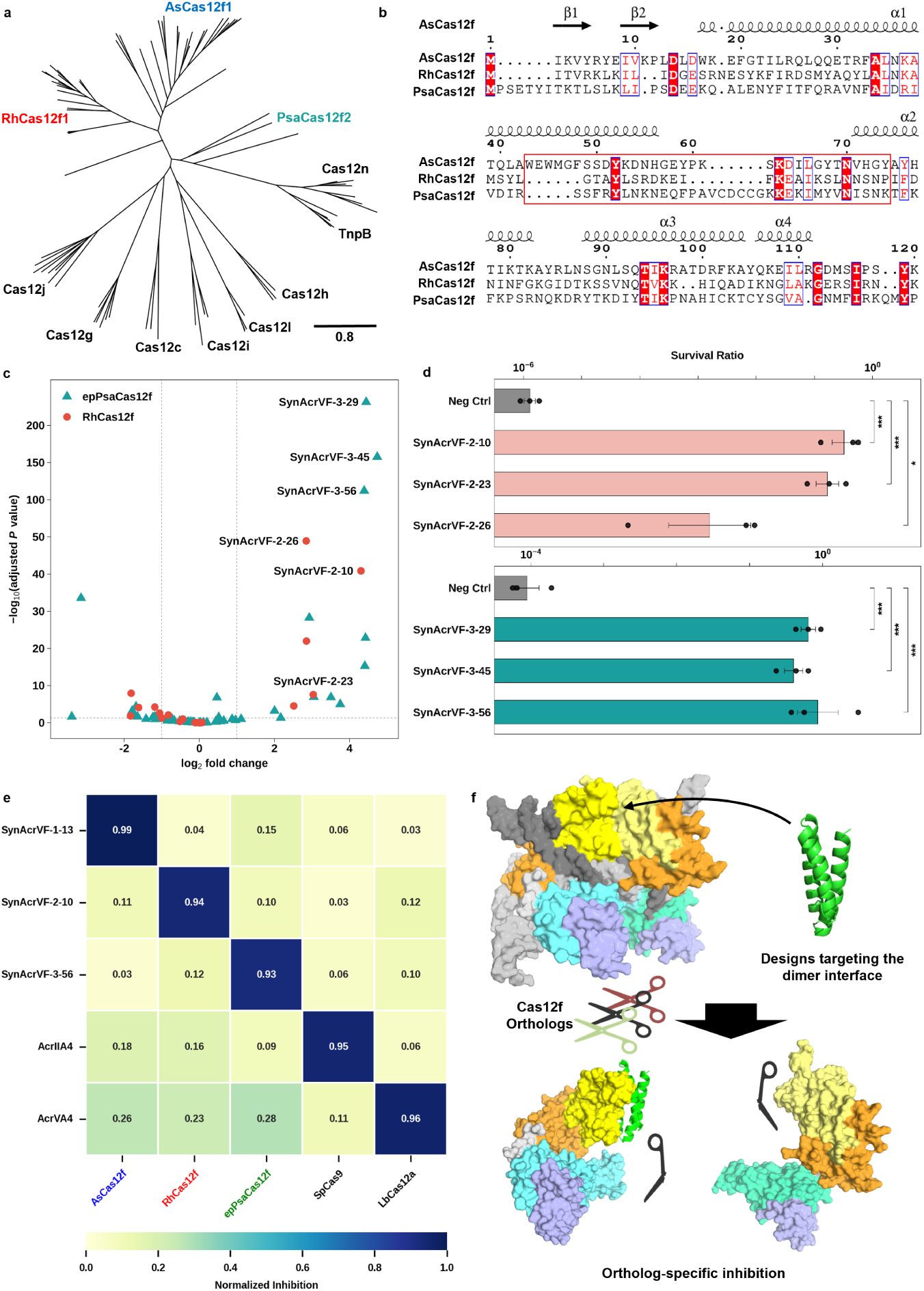
SynAcr design generalizes to phylogenetically distant Cas12f orthologs and yields orthogonal inhibitors. (a) Unrooted phylogeny of 88 Cas12-family and TnpB proteins. AsCas12f (blue) and RhCas12f (red) belong to distinct Cas12f1 clades, and PsaCas12f (turquoise) belongs to Cas12f2. Scale bar, 0.8 substitutions per site. (b) Structure-based alignment of the REC dimerization region (residues 1–120) in the three orthologs, with AsCas12f secondary structure above. Red boxes mark identical residues and blue outlines mark similar residues. The red frame marks the REC dimerization region in AsCas12f. (c) Volcano plot of the pooled RhCas12f (red circles) and epPsaCas12f (turquoise triangles) screens across three independent selections. Enriched designs are labeled. (d) Individual validation of the labeled candidates against RhCas12f and epPsaCas12f by plasmid interference. Bars show geometric mean survival ratios *±* s.e.m. Points represent independent colonies (*n* = 3). \**P* < 0.05; \*\*\**P* < 0.001. See **Supplementary Figure 10** for agar plates. (e) Cross-inhibition matrix for three SynAcrs, AcrIIA4, and AcrVA4 against AsCas12f, RhCas12f, epPsaCas12f, SpCas9, and LbCas12a. Scores are normalized to the GFP control for each nuclease (0, no protection; 1, complete protection). (f) Schematic of the design strategy used to generate ortholog-specific Cas12f inhibitors by targeting the dimerization interface.

For RhCas12f, we used chain A of the cryo-EM structure of the RhCas12f–sgRNA–target DNA complex as the design target [17]. We specified hotspot residues within the REC-domain dimerization interface (residues 35–65) and used BindCraft to generate *de novo* SynAcrs against this surface. A total of 88 candidate designs passed the computational filters, from which the 40 candidates with the highest ipTM scores were selected for pooled screening using the bacterial plasmid interference assay.

Pooled plasmid interference screening was performed in three independent replicates. For each candidate, we calculated an enrichment ratio by comparing its normalized abundance after kanamycin selection in the arabinose-induced population with that in the uninduced control population. SynAcrVF-2-10 was the most consistently enriched candidate, showing a mean enrichment of 19.8-fold across the triplicate datasets (**Fig. 4c**). SynAcrVF-2-23 and SynAcrVF-2-26 also exhibited reproducible enrichment of 8.2- and 7.2-fold, respectively.

We next applied the same strategy to epPsaCas12f. We used AlphaFold3 to predict the structure of the epPsaCas12f monomer and used this model as the BindCraft design target. We initially specified hotspot residues within the predicted REC-domain dimerization interface (residues 36–50 and 163–190); however, no designs targeting this region passed computational filters. Structural comparison with AsCas12f suggested that the predicted epPsaCas12f structure contains an additional loop near the REC interface, consistent with the greater length of Cas12f2 proteins, and that this loop is absent from AsCas12f (**Supplementary Figure 9**). This insertion appeared to partially occlude and interrupt the continuity of the target surface, which may have reduced its amenability to computational design.

Structural studies of AsCas12f and Un1Cas12f have shown that Cas12f dimerization involves both a symmetric REC–REC interface and an additional asymmetric RuvC–RuvC interface [6, 26]. We thus redirected the design campaign toward the predicted RuvC-associated interprotomer surface of epPsaCas12f, specifying residues 404–427 as hotspots. This campaign yielded 186 candidate designs that passed the computational filters, from which the 60 candidates with the highest ipTM scores were selected for pooled screening. Deep sequencing of three independent pooled selections identified SynAcrVF-3-29, SynAcrVF-3-45, and SynAcrVF-3-56 as consistently enriched hits across all three replicates, showing mean fold enrichments of 21.8-fold, 26.7-fold, and 21.0-fold, respectively (**Fig. 4c**).

The top hits against RhCas12f and epPsaCas12f were further validated individually by serial dilution in the bacterial interference assay. SynAcrVF-2-10 and SynAcrVF-2-23 robustly protected their encoding pTarget plasmids from RhCas12f-mediated interference, whereas SynAcrVF-2-26 conferred only modest protection (**Fig. 4d** and **Supplementary Figure 10**). The three SynAcr candidates targeting epPsaCas12f (SynAcrVF-3-29, SynAcrVF-3-45, and SynAcrVF-3-56) were individually cloned and evaluated by serial dilution plating. Under our assay conditions, epPsaCas12f showed lower apparent plasmid interference activity than AsCas12f and RhCas12f, as indicated by a background survival ratio of up to 10*^−^*^4^ in the negative control even under the most stringent induction condition tested. Despite this elevated background survival, expression of each of the three SynAcrs substantially increased the survival relative to the negative control (**Fig. 4d** and **Supplementary Figure 10**).

AlphaFold3 co-folding predictions were consistent with formation of the cognate complexes: SynAcrVF-2-10 and SynAcrVF-2-23 were predicted to bind RhCas12f with ipTM scores of 0.89 and 0.90, respectively, whereas SynAcrVF-3-29, SynAcrVF-3-45, and SynAcrVF-3-56 were predicted to engage the targeted RuvC-associated dimerization interface of epPsaCas12f with ipTM scores of 0.92, 0.84, and 0.84, respectively (**Supplementary Table 2**).

To test whether the observed protection reflected direct Cas12f inhibition rather than nonspecific fitness effects, we expressed each Cas12f, its cognate sgRNA, and each SynAcr separately in a cell-free transcription–translation system, combined the products, and quantified target DNA cleavage by qPCR. Inhibition of AsCas12f and RhCas12f by their cognate SynAcrs was recapitulated *in vitro*, consistent with the bacterial plasmid interference results (**Supplementary Figure 11**). By contrast, epPsaCas12f showed no reproducible *in vitro* cleavage activity under the conditions tested, precluding analogous evaluation of the SynAcrVF-3 candidates.

The avidity-based augmentation strategy developed for AsCas12f was extended to RhCas12f by targeting accessible hotspot residues within the RhCas12f REC domain adjacent to the primary SynAcrVF-2-10-binding interface. A fusion library comprising SynAcrVF-2-10 fused to 118 generatively designed secondary binders (labeled RH2B) targeting the RhCas12f REC-domain hotspots D25, K36, and P65 was subjected to selection under stringent bacterial plasmid-interference conditions. Deep sequencing identified SynAcrVF-2-10-42 as a strongly enriched variant in the surviving population (**Supplementary Figure 12**). SynAcrVF-2-10-42 restored survival to nearly 100%, whereas under these stringent selection conditions the parental monovalent SynAcrVF-2-10 yielded a survival ratio of only 10*^−^*^8^ (**Supplementary Figure 13**). RoseTTAFold3 prediction of the ternary complex suggested that the secondary binder RH2B-42 engaged the RhCas12f REC dimerization surface with a pairwise ipTM score of 0.90 while contacting an epitope adjacent to the site recognized by the primary SynAcrVF-2-10 (**Supplementary Figure 13**, **Supplementary Table 2**).

### A structural basis for ortholog selectivity

To evaluate the target specificity of the designed SynAcrs, we performed a systematic cross-inhibition analysis encompassing five CRISPR nucleases: AsCas12f, RhCas12f, epPsaCas12f, SpCas9, and LbCas12a. AcrIIA4 and AcrVA4, well-characterized natural Acrs targeting SpCas9 and LbCas12a, respectively, were also included as nuclease-specific controls [18, 34]. We tested all pairwise combinations of the five nucleases and five Acrs in a 5 *×* 5 Cas–Acr matrix, with GFP as the negative control for each nuclease; transformation and survival-ratio details are given in the Methods. Across the complete matrix, each Acr protected only against its cognate nuclease (**Fig. 4e**, **Supplementary Figure 8**, **Supplementary Figure 14**). Normalized inhibition scores ranged from 0.93 to 0.99 for the five cognate pairs. We also evaluated the cognate inhibitors of RhCas12f and epPsaCas12f in mammalian cells, where each reduced editing relative to the empty vector control (**Supplementary Figure 16**).

Structural comparison provided a potential explanation for the observed orthogonality. Using cealign in PyMOL, we aligned the experimental structures of AsCas12f (PDB 8J12) and RhCas12f (PDB 9NZP) with an AlphaFold3 model of epPsaCas12f, for which no experimental structure is available. We then compared the aligned structures with the predicted SynAcr-bound complexes to examine how the binding sites differed among the three orthologs. The comparison indicated that SynAcrVF-1-13 recognizes a surface-exposed region connecting the *α*1 and *α*2 helices within the AsCas12f REC dimerization interface, engaging a cluster of hydrophobic residues including W45, F48, Y52, and I65 (**Fig. 2c**). This region is poorly conserved in the other Cas12f orthologs (**Fig. 4b**). Similarly, SynAcrVF-2-10 is predicted to target the corresponding *α*1–*α*2 connecting region of the RhCas12f REC dimerization surface but to rely on a distinct set of side-chain interactions. Protein–Ligand Interaction Profiler (PLIP) analysis of the predicted SynAcrVF-2-10–RhCas12f complex identified contacts involving Y40, D49, I52, and I66 (**Supplementary Figure 15**) [35]. The corresponding residues differ substantially in the other Cas12f orthologs. Finally, SynAcrVF-3-56 is predicted to recognize an inter-helical region within the epPsaCas12f RuvC dimerization interface, including contacts with R413, R421, and E425. The corresponding positions in AsCas12f and RhCas12f are occupied by small neutral residues and therefore would not support the same charged interactions (**Supplementary Figure 15**). Together, these results support a model in which the designed SynAcrs selectively inhibit their cognate Cas12f orthologs by targeting distinct features of their dimerization interfaces (**Fig. 4f**).

## Discussion

By targeting the Cas12f dimerization interface, we designed ortholog-specific SynAcrs for three divergent Cas12f nucleases. Cryo-EM, mass photometry, and alanine scanning established that SynAcrVF-1-13 traps AsCas12f as an inactive monomer via its REC dimerization interface. Although the REC dimerization domains of AsCas12f, RhCas12f, and epPsaCas12f share only 19.8–25.9% sequence identity, the same pipeline produced distinct, ortholog-specific SynAcrs for each nuclease, showing that a conserved functional dependency remains targetable despite substantial sequence divergence. Together with previous reports of *de novo* inhibitors targeting oligomerization interfaces, our findings suggest that obligate oligomerization may represent a broadly exploitable vulnerability for inhibitor design [27, 28]. To our knowledge, these are the first reported inhibitors for any Cas12f nuclease, filling an important gap as more of this compact, phylogenetically diverse family is adapted for genome editing *in vivo* [26, 31, 36].

Compact binders in the 70–140-aa BindCraft window (210–420 bp, readily synthesized as oligo pools) sample localized surface patches and often yield modest initial potency. Appending a second, independently designed domain against an adjacent REC surface markedly improved inhibition for both AsCas12f and RhCas12f, increasing predicted buried target surface area by 87–94% for the AsCas12f fusions and by 51% for SynAcrVF-2-10-42 (**Supplementary Table 2**). The AsCas12f secondary binders AS2B-58 and AS2B-69 provided little or no protection when expressed alone (**Supplementary Figure 7**), indicating that they function as avidity handles that raise occupancy at the dimerization epitope through bivalent engagement rather than providing independent inhibition. This architecture separates functional importance from interface designability: an anchor module engages a functionally essential epitope while an avidity handle recruits binding energy from an adjacent, computationally favorable surface. Although multivalent engagement routinely improves neutralization and suppresses escape in antibodies and nanobodies, it remains little exploited in *de novo* inhibitor design, where candidates are typically screened as single domains [37, 38].

Dividing inhibitor design into two stages is advantageous when the productive functional epitope is unknown. Exploring multiple candidate surfaces together with paired avidity handles in one campaign causes combinatorial library growth, whereas staging uses experimental hits from a small first screen to constrain a small second screen, saving both compute and bench work. Sequential design can also exploit emergent interfaces inaccessible to one-step modeling. In the RhCas12f–SynAcrVF-2-10-42 complex, RH2B-42 contacts both RhCas12f and the pre-bound SynAcrVF-2-10 domain, forming a composite interface that may stabilize the complex despite a smaller increase in target buried surface area (**Supplementary Table 2**). Direct AlphaFold3 co-folding of all three chains failed to recover this geometry, which emerged only when RhCas12f–SynAcrVF-2-10 was folded first and passed into RoseTTAFold3 (**Supplementary Table 2**).

These SynAcrs extend recent AI-driven protein design pipelines that build binders directly from target structures rather than redesigning natural Acr scaffolds [39–42]. Prior *de novo* genome-editing regulators, including Cas13a inhibitors, SpCas9 REC1 binders, and an MLH1 binder that suppresses mismatch repair to raise prime editing efficiency, each engaged a single site through a single designed domain [21, 43, 44]. Our staged avidity approach also complements local interface refinement methods such as partial diffusion, which recently improved a C9 polymerization inhibitor 31-fold in affinity without substantially increasing buried surface area [45]. Partial diffusion refines an established binding geometry, whereas staged augmentation expands the interaction footprint onto a neighboring surface; the two strategies could be combined by applying partial diffusion to the functional anchor, the avidity handle, or both.

In summary, we report the first genetically encoded off-switches for the Cas12f nuclease family. Because both Cas12f and our SynAcrs are compact, even bivalent constructs add little to an AAV payload, enabling temporal, spatial, and tissue-specific control of Cas12f [10–14]. The strict orthogonality of these SynAcrs across Cas12f clades with distinct PAM preferences also sets the stage for independent, multiplexed control in the same cell. Moreover, because we generated functional SynAcrs directly from an AlphaFold3 model of epPsaCas12f, this workflow extends to newly discovered or engineered editors that lack experimental structures. More broadly, this work establishes divergent oligomerization interfaces as programmable control points and staged avidity engineering as a general route to potent *de novo* inhibitors.

## Methods

### Computational methods

#### Designing synthetic Cas12f hotspot binders with BindCraft

SynAcrs targeting various Cas12f nucleases were computationally designed using BindCraft [21]. The BindCraft software was installed according to the developer’s instructions. To generate peptide designs, the peptide_filters_relaxed filter set was used in combination with the peptide_4stage_multimer advanced settings.

For AsCas12f, chain A of the cryo-EM structure of the AsCas12f homodimer (PDB ID: 8J12) was used as the design template [26]. To accommodate target-size limitations of the design pipeline, the AsCas12f monomer was divided into two structured fragments spanning residues 1–210 and 219–422, with residues 211–218 excluded, and each fragment was used independently for binder design. Hotspot residues were specified within the REC-domain dimerization interface (residues 40–90), the PAM-interacting surface (residues 65–70 and 179–185), sgRNA-interacting surfaces (residues 143–149 and 352–360), and the RuvC catalytic region (D225 and E324). The BindCraft design campaign yielded 144 unique candidate binders that passed the computational filters, comprising 121 designs targeting the dimerization interface, 3 targeting the PAM-interacting surface, 11 targeting the sgRNA-interacting surfaces, and 9 targeting the RuvC region.

For RhCas12f, chain A of the cryo-EM structure of the RhCas12f–sgRNA–target DNA complex (PDB ID: 9NZP) was used as the design template [17]. Binder design was directed toward the REC-domain dimerization interface using residues 35–65 as the target region. Eighty-eight candidate designs passed the computational filters. We retained one ProteinMPNN-designed sequence per backbone, ranked the retained candidates by ipTM, and selected the top 40 for pooled experimental screening [22]. There is not an experimentally determined structure of epPsaCas12f. We therefore used an AlphaFold3-predicted monomeric structure as the design template [23]. Binder design was initially directed toward the predicted REC-domain dimerization interface, using residues 36–50 and 163–190 as hotspot regions. No designs targeting this surface passed the computational filters. We therefore redirected the design campaign toward the predicted RuvC-associated interprotomer interface and specified residues 404–427 as hotspots. This design campaign yielded 186 candidates that passed the computational filters, from which the 60 designs with the highest ipTM scores were selected for pooled experimental screening.

#### Secondary binder design with RFdiffusion3

Secondary binders targeting Cas12f complexes were designed using RFdiffusion3 (RFD3) and ProteinMPNN, implemented through the Rosetta Foundry pipeline [29, 41]. The design targets consisted of AsCas12f or RhCas12f complexed with SynAcrVF-1-13 or SynAcrVF-2-10, respectively. AlphaFold3-predicted structures of the Cas12f–primary SynAcr complexes were used as structural templates [23]. Truncated forms of the targets comprising the N-terminal REC lobe (residues 1–210 for AsCas12f and residues 1–195 for RhCas12f) were used for diffusion; for AsCas12f, the full-length target was used in parallel, as described below. During diffusion, the Cas12f target and its primary SynAcr were retained as separate fixed chains, while the length of the secondary binder was allowed to vary between 60 and 140 amino acids. RFD3 was run using 200 diffusion steps with otherwise default inference settings. Hotspot residues were specified using tip atoms, or all atoms where tip-atom specification was not applicable.

For AsCas12f, three regions within the REC domain, comprising residues 44–49, 73–76, and 150–154, were specified as hotspots. We selected these regions by visual inspection of the AsCas12f structure (PDB 8J12) because they were solvent-exposed and close to the predicted SynAcrVF-1-13 binding site. Both the full-length and the truncated target were used for each hotspot region, and 2,000 backbones were generated per combination, yielding 12,000 secondary-binder backbones in total. Amino acid sequences were designed for the generated backbones using ProteinMPNN with a sampling temperature of 0.1, generating one sequence per backbone.

Designed sequences were first filtered by requiring a sequence Shannon entropy greater than three and no more than three consecutive identical residues [46]. Structural predictions of the resulting candidate complexes were then performed using AlphaFold2 with default settings. Predicted complexes were then filtered using an interface predicted aligned error (PAE) below 10 Å [47]. Following these computational filters, 81 secondary-binder candidates were selected for experimental screening, including 15 designs targeting residues 44–49 and 66 designs targeting residues 73–76. No candidates targeting residues 150–154 passed the computational filters.

The same design pipeline and computational filtering criteria were applied to RhCas12f, using an AlphaFold3-predicted RhCas12f–SynAcrVF-2-10 complex as the structural template. Secondary-binder design was directed toward the REC-domain hotspot residues D25, K36, and P65, which are located adjacent to the predicted SynAcrVF-2-10-binding interface. A total of 14,400 secondary-binder backbones were generated using RFD3 and subsequently subjected to ProteinMPNN sequence design and AlphaFold2-based complex prediction. Following computational filtering, 344 secondary-binder candidates passed the filters, of which 34, 284, and 26 targeted D25, K36, and P65, respectively. From these, 118 candidates were selected for experimental screening to sample all three hotspots.

The selected secondary binders were fused to the C terminus of their corresponding primary SynAcr through a 15-amino-acid flexible Gly–Ser linker (GGGGSGGGGSGGGGS), yielding 81 SynAcrVF-1-13-based constructs for AsCas12f and 118 SynAcrVF-2-10-based constructs for RhCas12f. Based on the estimated separation between the two binders, a 15-residue linker appeared long enough to span the two sites.

#### Structural modeling of SynAcr hits

We modeled SynAcr hits in complex with their cognate Cas12f targets using AlphaFold3 (v3.0.4) and RoseTTAFold3 [23, 48]. Each run used five seeds with five diffusion samples per seed. The modeled regions comprised AsCas12f residues 1–210, RhCas12f residues 1–195, and epPsaCas12f residues 349–586. All epPsaCas12f residue numbers refer to the full-length sequence. Full-length target alignments were cropped to the modeled regions, and designed binders were supplied without alignments or templates. The two AsCas12f ternary complexes were modeled using AlphaFold3, each with SynAcrVF-1-13 and one secondary binder. The reported RhCas12f ternary pose was obtained only in the staged RoseTTAFold3 prediction, in which the secondary binder was added to the RhCas12f–SynAcrVF-2-10 binary model. For each complex, models were superposed on the Cas12f chain and clustered by binder C*α* RMSD using single linkage with a 3 Å cutoff; the largest cluster was taken as the consensus pose, and the highest-ipTM model within that cluster is the one reported.

#### Differential abundance analysis of pooled screens

Differential abundance analysis was performed using DESeq2 (version 1.50.2) in R (version 4.5.1) to evaluate candidate enrichment [49]. Matched induced and uninduced samples from all three biological replicates were analyzed together, with biological replicate and induction condition included in the DESeq2 design. No minimum raw read-count threshold was imposed before DESeq2 analysis. Designs absent from an individual sample were assigned a count of zero and retained in the analysis; no pseudocount was added to designs that dropped out completely in one condition. Size factors were estimated using the poscounts method, and log2 fold changes were shrunk using apeglm (version 1.32.0) to reduce noise from low-count designs [50]. *P* values were adjusted for multiple testing using the Benjamini–Hochberg procedure. For downstream identification of enriched candidates, results were required to have a baseMean of at least 5, an lfcSE of no greater than 2, an adjusted *P* value below 0.05, and a positive shrunken log2 fold change. For quantitative reporting, relative enrichment values for individual hits were calculated as 2^log2 FC^ using the shrunken log2 fold-change values. Volcano plots were generated from the shrunken DESeq2 results to visualize the relationship between effect size and statistical significance for each comparison; reference thresholds were set at an absolute log2 fold change of 1 and an adjusted *P* value of 0.05.

#### Scoring SynAcr specificity

Acr specificity was analyzed from survival ratio measurements. To account for differences in basal killing efficiencies across CRISPR systems, survival ratios were normalized separately for each CRISPR protein using the corresponding non-inhibitory GFP control as the Cas-specific baseline. The relative inhibition score was calculated as Score = 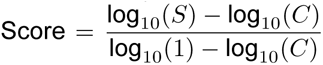, where *S* represents the survival ratio for each Acr against a specific Cas protein, and *C* represents the survival ratio of the negative control specific to that Cas protein. A pseudocount of 10*^−^*^10^ was added only when no surviving colonies were observed. Normalized scores were visualized as a heatmap using seaborn in Python [51].

#### Phylogenetic tree of Cas12f sequences

A total of 88 representative Cas12-family and TnpB amino acid sequences reported in previous studies, including AsCas12f, RhCas12f, and epPsaCas12f, were aligned in Geneious Prime 2026.1.2 using MAFFT [17, 32, 52]. A phylogenetic tree was subsequently constructed using FastTree with the Gamma20 likelihood model [53]. The resulting tree was rendered in Geneious Prime as an unrooted tree.

### Experimental methods

#### Cloning of Cas12f and SynAcr expression constructs

All gene blocks were purchased from Twist, DNA primers from IDT, and enzymes from New England Biolabs. All plasmids used in this study are listed in **Supplementary Data 1**. Plasmid pIF1464 (pTarget-GFP), which encodes GFP in place of a SynAcr, was derived from the pZE21-GFP expression plasmid used by Forsberg et al. [24]. The *tetR* expression cassette was introduced into the pZE21 backbone to enable TetR-regulated expression from the PLtetO-1 promoter. A PCSK9-derived protospacer and its cognate PAM sequence were additionally introduced into the plasmid to enable nuclease-dependent cleavage. GFP was subsequently replaced with BindCraft-designed SynAcrs via AarI-mediated Golden Gate assembly.

Plasmid pIF1485 (pNuclease-AsCas12f plasmid) was generated by replacing SpCas9 and its corresponding sgRNAs in the previously described pSpyCas9 backbone with the indicated Cas12f ortholog and its cognate sgRNAs targeting pIF1464 [24].

#### sgRNA preparation

DNA templates for sgRNA production were generated by PCR from gene blocks. sgRNA sequences are listed in **Supplementary Data 2**. sgRNAs were prepared by *in vitro* transcription using T7 RNA polymerase (NEB) following the manufacturer’s protocol. Briefly, 50 µL reactions were set up with 2 µg of DNA template, 2 mM NTP mix, 1 mM DTT, and 5 µL of T7 RNA polymerase. Reactions were incubated at 37 °C overnight before being treated with DNase-XT (NEB) at 37 °C for 1 h. sgRNAs were then purified using the RNA Clean Kit (NEB). RNA integrity and size were assessed by electrophoresis on a 1.5% agarose gel, and sgRNA concentrations were measured using a NanoDrop spectrophotometer (Thermo Fisher Scientific).

#### Protein expression

N-terminal His-tagged and SUMO-tagged AsCas12f was overexpressed in *E. coli* BL21(DE3). *E. coli* harboring the expression plasmid were cultured in 2*×*YT broth at 37 °C until the optical density at 600 nm (OD_600_) reached 0.6. Protein expression was induced with 0.25 mM isopropylthio-*β*-galactoside (IPTG). Bacteria were further cultured at 18 °C for 24 h before collection. Cell pellets were resuspended in lysis buffer (20 mM Tris-HCl pH 7.5, 1 M NaCl, 10 mM imidazole, 1 mM DTT) and lysed by sonication. Lysates were cleared by centrifugation and incubated with Ni-NTA beads (QIAGEN) that were pre-equilibrated in lysis buffer. After 1 h of agitation, the beads were packed into a column and washed with wash buffer (20 mM Tris-HCl pH 7.5, 1 M NaCl, 50 mM imidazole, 1 mM DTT). Proteins were eluted with 15 mL of elution buffer (20 mM Tris-HCl, pH 7.5, 1 M NaCl, 250 mM imidazole, 1 mM DTT), and concentrated using a 30-kDa Amicon Ultra-15 Centrifugal Filter (MilliporeSigma). The N-terminal His-SUMO tag was then cleaved with SUMO protease. Following cleavage, AsCas12f was further purified by size-exclusion chromatography on a Superdex 200 Increase 10/300 GL column (GE Healthcare) using a buffer containing 20 mM Tris-HCl pH 7.5, 1 M NaCl and 1 mM DTT. Purified AsCas12f protein was flash-frozen and stored at −80 °C.

N-terminal His-tagged and SUMO-tagged SynAcrVF-1-13, SynAcrVF-1-13-58, and SynAcrVF-1-13-69 were overexpressed in *E. coli* BL21(DE3). *E. coli* harboring the expression plasmid were cultured in 2*×*YT broth at 37 °C until the optical density at 600 nm (OD_600_) reached 0.6. Protein expression was induced by isopropylthio-*β*-galactoside (IPTG) at 0.25 mM. Bacteria were further cultured at 18 °C for 24 h before collection. Cell pellets were resuspended in lysis buffer (20 mM Tris-HCl pH 7.5, 0.5 M NaCl, 10 mM imidazole, 1 mM DTT) and lysed by sonication. Lysates were cleared by centrifugation and incubated with Ni-NTA beads (QIAGEN) that were pre-equilibrated in lysis buffer. After 1 h of agitation, the beads were packed into a column and washed with wash buffer (20 mM Tris-HCl pH 7.5, 0.5 M NaCl, 50 mM imidazole, 1 mM DTT). Proteins were eluted with 15 mL of elution buffer (20 mM Tris-HCl, pH 7.5, 0.5 M NaCl, 250 mM imidazole, 1 mM DTT), and concentrated using a 3-kDa Amicon Ultra-15 Centrifugal Filter (MilliporeSigma). The N-terminal His-SUMO tag was then cleaved with SUMO protease. Following cleavage, the SynAcr proteins were further purified by size-exclusion chromatography on a Superdex 200 Increase 10/300 GL column (GE Healthcare) using a buffer containing 20 mM Tris-HCl pH 7.5, 0.5 M NaCl and 1 mM DTT. Purified SynAcr proteins were flash-frozen and stored at −80 °C.

#### Cryo-EM sample preparation and data processing

The coding sequences of AsCas12f and SynAcrVF-1-13 were cloned separately into pET29b expression vectors. Protein expression was induced overnight in *E. coli* BL21(DE3) (NEB) with 0.5 mM IPTG at 16 °C. Cells were harvested by centrifugation and lysed by sonication in lysis buffer (20 mM HEPES, pH 7.5, 500 mM NaCl, and 10 mM imidazole). Lysates were clarified by centrifugation at 38,000 g for 45 min at 4 °C, and the resulting supernatants were loaded onto a HisTrap HP column (Cytiva) for affinity purification. Bound proteins were eluted using an imidazole gradient.

Purified AsCas12f and SynAcrVF-1-13 were mixed to assemble the complex, concentrated, and subjected to size-exclusion chromatography (SEC) on a Superdex 200 Increase 10/300 column (Cytiva) pre-equilibrated with SEC buffer (20 mM HEPES, pH 7.5, 200 mM NaCl, 0.5 mM TCEP, 5% glycerol, and 10 mM MgCl_2_). Peak fractions were analyzed by SDS-PAGE (**Supplementary Figure 2**). Fractions corresponding to the AsCas12f–SynAcrVF-1-13 complex were pooled, flash-frozen in liquid nitrogen, and stored at −80 °C. For cryo-EM grid preparation, 2.5 µL of sample at an *A*_280_ of 0.4 was applied to Quantifoil R1.2/1.3 400-mesh copper grids that had been plasma-cleaned for 30 s using a Solarus 950 plasma cleaner (Gatan). Grids were blotted for 10 s at a blot force of 0 using a Vitrobot Mark IV (Thermo Fisher Scientific) maintained at 4 °C and 100% humidity, and subsequently plunge-frozen in liquid ethane. Vitrified grids were stored in liquid nitrogen until imaging.

Cryo-EM data were collected using SerialEM [54] on an FEI Glacios cryo-transmission electron microscope equipped with a Falcon 4i detector. Images were acquired at a calibrated pixel size of 0.933 Å with a defocus range of -1.5 to −2.5 µm. A total of 1,703 accepted micrographs were subjected to motion correction and contrast transfer function (CTF) estimation in cryoSPARC Live [55].

Initial particle picking was performed using the cryoSPARC blob picker with a particle diameter range of 60–160 Å. A total of 2,293,996 particles were extracted using a box size of 256 pixels and Fourier-cropped to 128 pixels, followed by multiple rounds of 2D classification into 50 classes. One high-quality 2D class containing 41,351 particles was selected for Topaz cross-validation and training to generate deep-learning-based particle-picking models [56]. Three independently trained models were subsequently used for particle picking with Topaz, followed by re-extraction from the original micrographs using a box size of 256 pixels.

After removal of duplicate particles, 1,686,147 particles were retained and subjected to additional rounds of 2D classification. Finally, 527,662 particles were re-extracted from denoised micrographs using a box size of 256 pixels and subjected to *ab initio* reconstruction into three classes. The best class, comprising 184,554 particles, was selected for further non-uniform refinement yielding a reconstruction with a global resolution of 6.56 Å (gold-standard Fourier shell correlation (FSC), 0.143 cutoff) that was used for rigid-body fitting of the AsCas12f REC domain (8J12) and AlphaFold3 prediction of the AsCas12f–SynAcrVF-1-13 complex (**Supplementary Figure 3**). Data collection, refinement and validation statistics are reported in **Supplementary Table 3**.

#### Selection of *de novo* designed SynAcrs

For SynAcr selection against AsCas12f or RhCas12f, 1 µg of each pooled library, comprising 40 designs per library, was electroporated into an *E. coli* BL21-AI strain containing the spectinomycin (Spec)-marked AsCas12f or RhCas12f expression plasmid (pIF1485 and pIF1486, respectively). As a negative control, 1 µg of pIF1464 was transformed in parallel. All electroporations were performed in a 1 mm cuvette using a Bio-Rad MicroPulser. Following electroporation, cells were recovered for 3 h at 30 °C in SOC medium and plated to obtain transformants. More than 1,000 independent colonies were obtained for each library and pooled by scraping, corresponding to a minimum theoretical library coverage of *>* 25-fold per design. Deep sequencing of the input pools detected 37 of 40 AsCas12f designs and 39 of 40 RhCas12f designs. The pooled transformant population was divided into three independent cultures and grown overnight at 30 °C in LB containing 50 µg mL*^−^*^1^ Spec, 50 µg mL*^−^*^1^ kanamycin (Kan), and 1% glucose. These cultures were carried through the subsequent induction and selection steps as biological replicates. For each replicate, 40 µL of the overnight culture was inoculated into 1 mL of LB containing 50 µg mL*^−^*^1^ Spec, 50 µg mL*^−^*^1^ Kan, 1% glucose, 100 ng mL*^−^*^1^ doxycycline, and 0.5 mM IPTG and cultured for 2 h, resulting in a starting OD of approximately 0.05–0.1. Subsequently, 40 µL of each culture was transferred into each of two matched 1-mL selection cultures containing LB supplemented with 50 µg mL*^−^*^1^ Spec, 100 ng mL*^−^*^1^ doxycycline, and 0.5 mM IPTG, either with or without 0.2% arabinose. After 6 h under selective conditions, samples were titered on Spec or Kan/Spec agar plates. Survival ratios were calculated as the number of colonies on Kan/Spec plates divided by the number of colonies on Spec plates. For SynAcr selection against epPsaCas12f, the same procedure was used with a 60-member library, corresponding to a minimum theoretical coverage of *>* 16.7-fold per design; 60 of 60 designs were detected in the input pool by deep sequencing. Cultures were incubated for 20 h under selective conditions instead of 6 h.

To increase the sensitivity of the assay, pIF1480 was generated by replacing the pBR322 origin of replication in pIF1465 with the p15A origin. A library of 81 newly designed secondary binders was fused to the C terminus of SynAcrVF-1-13 through a Gly–Ser linker and cloned into pIF1480. For bivalent SynAcr selection against AsCas12f, 1 µg of the pooled library was electroporated into an *E. coli* BL21-AI strain containing pIF1485. As a control, 1 µg of the parental pIF1480 plasmid was transformed in parallel. More than 1,000 independent transformants were obtained and pooled by scraping, corresponding to a minimum theoretical coverage of *>* 12.3-fold per design; 70 of 81 designs were detected in the input pool by deep sequencing. The pooled transformant population was divided into three independent cultures and grown overnight at 30 °C in LB containing 50 µg mL*^−^*^1^ Spec, 50 µg mL*^−^*^1^ Kan, and 1% glucose. For each replicate, 40 µL of the overnight culture was inoculated into 1 mL of LB containing 50 µg mL*^−^*^1^ Spec, 50 µg mL*^−^*^1^ Kan, 1% glucose, 50 ng mL*^−^*^1^ doxycycline, and 0.5 mM IPTG and cultured for 2 h. Subsequently, 40 µL was transferred into each of two matched 1-mL selection cultures containing LB supplemented with 50 µg mL*^−^*^1^ Spec, 50 ng mL*^−^*^1^ doxycycline, and 0.5 mM IPTG, either with or without 0.8% arabinose. After 6 h under selective conditions, samples were titered on Spec or Kan/Spec agar plates. For bivalent SynAcr selection against RhCas12f, the same procedure was used with a library of 118 secondary binders fused to the C terminus of SynAcrVF-2-10 and with the parental pIF1483 plasmid (pSC101 origin) as the control. More than 1,000 independent transformants were obtained and pooled by scraping, corresponding to a minimum theoretical coverage of *>* 8.5-fold per design; 118 of 118 designs were detected in the input pool by deep sequencing.

For individual validation, selected SynAcr candidates were individually cloned into the corresponding pIF plasmids and transformed into BL21-AI cells carrying the cognate Cas12f expression plasmid. Three independent colonies were tested for each construct. Cultures were subjected to the same induction and selection conditions used for the corresponding pooled screen and were serially diluted and plated on Spec and Kan/Spec agar to compare plasmid survival between candidate SynAcrs and the corresponding control constructs.

#### Measuring the specificity of SynAcrs against Cas orthologs

To evaluate the specificity of SynAcrs, 1 µg of each Acr-encoding target plasmid (pTarget-SynAcrVF-1-13, pTarget-SynAcrVF-2-10, pTarget-SynAcrVF-3-56, pTarget-AcrIIA4, and pTarget-AcrVA4) was electroporated into *E. coli* BL21-AI strains harboring Spec-marked expression plasmids encoding individual Cas nucleases, including AsCas12f, RhCas12f, epPsaCas12f, SpCas9, and LbCas12a. As a negative control for each nuclease, 1 µg of pTarget-GFP was transformed in parallel. Following electroporation, cells were recovered in SOC medium for 3 h at 30 °C. The recovered cells were then inoculated into 1 mL of LB broth supplemented with 50 µg mL*^−^*^1^ Spec, 50 µg mL*^−^*^1^ Kan, 1% glucose, 100 ng mL*^−^*^1^ doxycycline, and 0.5 mM IPTG, and incubated for 2 h. Subsequently, the cultures were subcultured into two new tubes containing 1 mL of LB broth with 50 µg mL*^−^*^1^ Spec, 100 ng mL*^−^*^1^ doxycycline, and 0.5 mM IPTG, either in the presence or absence of 0.2% arabinose. After 6 h of incubation under selective conditions, or 20 h for assays involving epPsaCas12f selection, all samples were serially diluted and titered on Spec or Kan/Spec agar plates. Survival ratios were calculated as the number of colonies on Kan/Spec plates divided by the number of colonies on Spec plates. All experiments were performed in triplicate using three independent colonies.

#### Next-generation sequencing and read processing

Following selection, plasmid DNA was extracted from the selected bacterial cultures. Full-length designed DNA inserts were PCR amplified from 10 ng of recovered plasmid DNA using KOD One PCR Master Mix (TOYOBO) with primers pTarget-Seq-FW and pTarget-Seq-RV (**Supplementary Table 1**). PCR amplification was performed for 25 cycles. Amplicons were purified and adjusted to 20 ng *µ*L*^−^*^1^, and 10 µL of each sample was submitted to Plasmidsaurus for Oxford Nanopore sequencing. Sequencing was performed to a depth of 5,000 reads per sample.

Sequencing reads were first assessed using FastQC and processed to retain reads containing the expected amplicon structure [57]. Constant flanking regions and adapter sequences were trimmed using Cutadapt, and reads shorter than 60 bp after trimming were discarded [58]. Trimmed reads were aligned to a reference FASTA containing the expected designed DNA insert sequences using minimap2 with the map-ont preset [59]. Alignments were processed using samtools, and reads mapping to each design were counted to generate a design-by-sample count matrix [60].

#### Cell-free transcription and translation assays

Cas12f activity and SynAcr-mediated inhibition were evaluated using the PURExpress In Vitro Protein Synthesis Kit (NEB, E6800), a reconstituted cell-free transcription–translation system. The Cas12f nuclease, its cognate sgRNA, and the corresponding SynAcr were expressed in separate *in vitro* transcription and translation (IVTT) reactions at 37 °C for 2 h using DNA template concentrations of 40 nM, 4 nM, and 40 nM, respectively. Cleavage reactions contained 0.5 µL of the Cas12f IVTT product, 0.3 µL of the sgRNA IVTT product, and 1.3 µL of the SynAcr IVTT product in 1*×* NEB CutSmart buffer, with a total reaction volume of 3 µL. The target DNA substrate containing the cognate protospacer and PAM was added to a final concentration of 1 nM. For the uninhibited control, labeled AsCas12f (+) or RhCas12f (+) in the figures, the SynAcr IVTT product was replaced with an equal volume of buffer. AcrIIA4 served as the negative control for SynAcr-mediated inhibition and is labeled Neg Ctrl in the figures. Cleavage reactions were incubated at 45 °C for 1 h.

Following cleavage, each 3 µL reaction was diluted with 197 µL of water and treated with Proteinase K (Thermo Fisher Scientific, EO0491) at a final concentration of 0.1 mg mL*^−^*^1^. Samples were incubated at 55 °C for 10 min and then at 95 °C for 10 min. Residual intact target DNA was quantified by qPCR using 1 µL of each treated sample, PowerTrack SYBR Green Master Mix (Applied Biosystems, A46012), and primers flanking the Cas12f cleavage site (**Supplementary Table 1**). qPCR was performed on a LightCycler 96 (Roche) with initial denaturation at 95 °C for 120 s, followed by 40 cycles of denaturation at 95 °C for 15 s and annealing/extension at 60 °C for 60 s.

Each condition was evaluated in two independent IVTT experiments (*n* = 2), and each treated sample was assayed by qPCR. Points represent individual experiments, bars show the mean Cq, and error bars indicate the s.e.m. All comparisons shown were made against the corresponding uninhibited control using two-tailed unpaired Welch’s *t*-tests on raw Cq values (\*\**P* < 0.01; ns, not significant). No adjustment was made for multiple comparisons.

#### *In vitro* cleavage assays

The dsDNA substrate was prepared by PCR amplification of a 3-kb region spanning the kanamycin-targeting cleavage site used in the plasmid interference assay. *In vitro* DNA cleavage reactions were performed in a final volume of 20 µL containing gel-purified dsDNA substrate (5 nM), sgRNA (500 nM), and AsCas12f protein (500 nM) in reaction buffer (10 mM Tris-HCl, pH 7.5, 10 mM MgCl_2_, 50 mM NaCl). For inhibition assays, SynAcr proteins were titrated over 0–50 µM for monovalent SynAcrVF-1-13 and 0–8 µM for bivalent SynAcrs. SynAcr and AsCas12f were pre-incubated at 37 °C for 10 min in reaction buffer before cleavage was initiated by simultaneous addition of sgRNA and dsDNA substrate. Reactions were incubated at 45 °C for 1 h and quenched by adding 5 µL of SDS-loading dye (NEB). The cleavage products were analyzed by 1% agarose gel electrophoresis. Band intensities were quantified using ImageJ [61]. The fraction of DNA cleaved was quantified from gel-band intensities and normalized to the uninhibited AsCas12f control. IC_50_ values were determined by nonlinear regression using a four-parameter logistic sigmoidal dose-response model in GraphPad Prism 11.0.2 and are reported as best-fit values *±* standard error (s.e.), with parameter uncertainties estimated using the asymptotic approximation. Each dose-response curve was fit to three independent reactions.

#### Mass photometry

Mass photometry measurements were performed using a Refeyn TwoMP instrument [62]. Microscope coverslips (VWR) were assembled into flow chambers using double-sided tape. Mass calibration was performed using bovine serum albumin, with the monomeric and dimeric species assigned molecular masses of approximately 66 and 132 kDa, respectively. Samples contained 20 nM AsCas12f, 20 nM sgRNA, and, where indicated, 40 nM SynAcrVF-1-13, SynAcrVF-1-13-58, or SynAcrVF-1-13-69. Sample components were mixed simultaneously in PBS immediately before measurement. Each condition was measured in duplicate. For each measurement, 10 µL of sample was introduced into the flow chamber, and one 60-s movie was recorded after the microscope was brought into focus. Movies were acquired using AcquireMP at 1 kHz with exposure times ranging from 0.6 to 1.0 ms, adjusted to maximize camera counts while avoiding saturation. Movies were analyzed using DiscoverMP (Refeyn). Gaussian peaks were identified and fitted automatically in DiscoverMP without manual specification of mass-fitting windows. Monomeric and dimeric populations were assigned from the corresponding peaks in the mass histograms. Each histogram shows particle counts from one of the two acquisitions.

#### Mammalian interference assays

Inhibition of AsCas12f-HKRA activity was evaluated using a fluorescence-based *mCherry* disruption assay in HEK293T cells (ATCC CRL-3216, RRID:CVCL_0063). HEK293T cells, originally designated 293tsA1609neo, are derived from HEK293 cells and express SV40 large T antigen. A doxycycline-inducible *mCherry* reporter was integrated into a Bxb1 landing pad at the *AAVS1* safe-harbor locus to generate HEK293T *AAVS1*::*mCherry* cells [63]. Cells were maintained at 37 °C and 5% CO_2_ in DMEM (Gibco) supplemented with 10% (vol/vol) fetal bovine serum (Gibco) and 1*×* penicillin–streptomycin (Gibco). Cells were kept below 90% confluence and passaged every 2–3 days. The cells were tested for mycoplasma before the experiments [64].

For inhibition assays, HEK293T *AAVS1*::*mCherry* cells were seeded in 96-well plates in DMEM supplemented with 10% (vol/vol) fetal bovine serum 24 h before transfection. At 70% confluence, cells were co-transfected with 100 ng of pNuclease and 100 ng of pAcr per well (1:1 mass ratio, 200 ng total DNA) using 0.5 µL of Lipofectamine 2000 (Invitrogen) in Opti-MEM. The pNuclease plasmid expressed AsCas12f-HKRA and EGFP under a CAG promoter and an *mCherry*-targeting sgRNA (en_v2.1 scaffold; pIF1208) under a U6 promoter [26, 36]. The pAcr construct expressed SynAcrVF-1-13 under a CMV promoter, with a nuclear localization signal (NLS) attached to the protein’s C terminus via a peptide linker (pIF1624). The controls were a CMV-driven AcrIIA4 construct with an N-terminal NLS (pIF1174) and an empty vector (pIF1450). Both pIF1624 and pIF1450 expressed mTagBFP under an SV40 promoter.

Seventy-two hours after transfection, the medium was replaced with DMEM supplemented with 10% (vol/vol) fetal bovine serum, 1*×* penicillin–streptomycin, and 2 µg mL*^−^*^1^ doxycycline to induce *mCherry* expression. After an additional 72 h, cells were trypsinized, collected, and analyzed on an SA3800 Spectral Cell Analyzer (Sony). Singlets were gated and classified as mCherry-positive or mCherry-negative. For each sample, editing efficiency was calculated as the percentage of gated singlets that were mCherry-negative. AsCas12f-HKRA expressed with a scrambled sgRNA served as the background control. Background-corrected editing efficiency was calculated by subtracting the percentage of mCherry-negative singlets in the scrambled-sgRNA control from the corresponding percentage in each sample. Data are reported as the mean *±* s.d. across three independent transfections per condition (*n* = 3). Each inhibitor condition was compared with the empty vector control using a two-tailed unpaired *t*-test (**Table 1**).

**Table 1:**
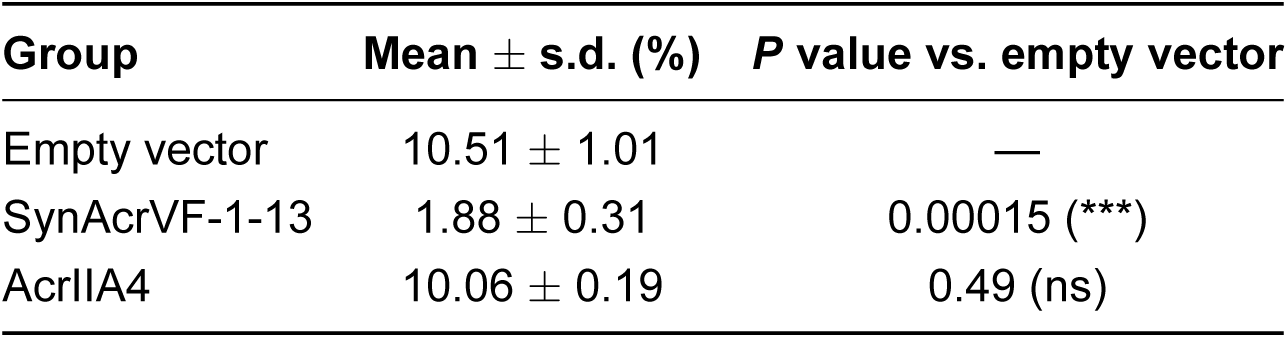
AsCas12f-HKRA editing in HEK293T cells. Values represent the percentage of mCherry-negative singlets (mean *±* s.d., *n* = 3). Each inhibitor condition was compared with the empty vector control using a two-tailed unpaired *t*-test. \*\*\**P* < 0.001; ns, not significant.

Inhibition of enRhCas12f, the engineered RhCas12f1 variant of Kong et al. [31], and of epPsaCas12f was assessed in the same HEK293T *AAVS1*::*mCherry* reporter assay (**Supplementary Figure 16**). Both nucleases were expressed in mammalian cells from human codon-optimized coding sequences, prepared independently for each ortholog; the epPsaCas12f protein sequence is identical to that of the construct used in the bacterial and cell-free assays. Cells were seeded, co-transfected, induced, harvested, and gated as described above for AsCas12f-HKRA. The pNuclease plasmid expressed NLS-enRhCas12f (pIF1617) or NLS-epPsaCas12f (pIF1172), each together with its cognate *mCherry*-targeting sgRNA. The pAcr constructs expressed SynAcrVF-2-10 (pIF1618), SynAcrVF-2-23 (pIF1619), SynAcrVF-3-29 (pIF1621), SynAcrVF-3-45 (pIF1622), or SynAcrVF-3-56 (pIF1623), each with an N-terminal NLS and mTagBFP as a transfection marker; the empty vector control was pIF1450, as above.

### Statistics and reproducibility

No statistical method was used to predetermine sample size, no data were excluded from the analyses, the experiments were not randomized, and the investigators were not blinded to allocation during experiments and outcome assessment.

Pooled selections were performed as three independent biological replicates. Differential abundance was assessed with DESeq2 (version 1.50.2) in R (version 4.5.1), with biological replicate and induction condition in the design, poscounts size factors, apeglm shrinkage of log2 fold changes, and Benjamini–Hochberg adjustment for multiple testing [49, 50]. Designs were called as enriched when they had a baseMean of at least 5, an lfcSE no greater than 2, a positive shrunken log2 fold change, and an adjusted *P* value below 0.05.

Bacterial plasmid interference and specificity assays were performed using three independent colonies per condition (*n* = 3). For each replicate, the survival ratio was calculated by dividing the number of colonies on Kan/Spec agar by the number on Spec agar. Bars show geometric mean survival ratios, with error bars spanning *±* 1 s.e.m. of the log_10_-transformed values, displayed on a logarithmic axis. Pairwise comparisons were performed on log_10_-transformed survival ratios using two-tailed unpaired *t*-tests. IVTT cleavage assays were performed in two independent experiments per condition (*n* = 2), and each treated sample was assayed once by qPCR. Bars show the arithmetic mean of the raw Cq values *±* s.e.m. For all IVTT comparisons shown, raw Cq values were compared with those for the corresponding uninhibited control, labeled AsCas12f (+) or RhCas12f (+) in the figures, using two-tailed unpaired *t*-tests. Welch’s correction was used for all colony-forming unit (CFU) and IVTT comparisons; the mammalian editing comparisons used the equal-variance (Student’s) *t*-test.

All constructs used in the selection and editing experiments were validated by sequencing, and every enriched design was re-tested as an individual clone.

## Data availability

All data generated or analyzed during this study are included in this published article and its supplementary information files. The raw nanopore sequencing reads from the pooled SynAcr selections will be deposited in the NCBI Sequence Read Archive prior to publication. Previously published structures used as design templates in this work are available in the Protein Data Bank under accession codes 8J12 for AsCas12f and 9NZP for RhCas12f. The cryo-EM map generated in this study has been deposited to the Electron Microscopy Data Bank with the accession code: EMD-90372. Plasmids generated in this study and listed in **Supplementary Data 1** will be made available from Addgene or by request. Full details of the experimental procedures and data analysis methods are available in the Methods section of this paper, and source data underlying the graphs will be provided with the published article. Additional reagents are available from the corresponding authors upon reasonable request.

## Code availability

Configuration files and analysis code generated for this study will be made publicly available on GitHub (https://github.com/FinkelsteinLab) prior to publication. This includes the BindCraft target definitions, hotspot specifications and filter settings used for each design campaign; the RFdiffusion3 and ProteinMPNN run configurations for the secondary-binder campaigns; the read-processing pipeline used to generate the design-by-sample count matrices; the DESeq2 differential-abundance analysis; and the SynAcr specificity-scoring and plotting scripts. BindCraft, RFdiffusion3, ProteinMPNN, AlphaFold2, AlphaFold3, RoseTTAFold3, cryoSPARC, Topaz, DESeq2, apeglm, Cutadapt, minimap2, samtools, FastQC, and PLIP were used as published; no modifications were made to these packages.

## Supplementary Information

Supplementary Information includes 16 supplementary figures and 3 supplementary tables. Supplementary Data 1 and Supplementary Data 2 are provided as separate spreadsheet files.

## Declarations

### Author contributions

A.D.E. and I.J.F. conceived the project. D.-W.K. designed the SynAcrs and secondary binders, built the bacterial plasmid interference assay, performed the pooled selections and individual validations, created the Cas–Acr cross-inhibition matrix, purified the proteins, and performed the *in vitro* cleavage assay and mass photometry. C.-H.M. performed all mammalian experiments and analyzed the data. K.G. purified the proteins, collected the cryo-EM data, and performed data processing and structural analysis. M.L.H. designed the secondary binders. D.H.C. performed the next-generation sequencing analysis and prepared the enrichment plots. K.L.E. performed the cell-free transcription–translation assays. H.Z. and P.C. helped establish the experimental assays. C.O.W. supervised the computational design and analysis. D.W.T. supervised the structural work. A.D.E. and I.J.F. secured the funding and supervised the project. I.J.F. prepared the figures and wrote the manuscript with input from all co-authors.

## Acknowledgments

We thank all members of the Finkelstein and Ellington labs for discussions. This material is based upon work supported by the Defense Advanced Research Projects Agency (DARPA) under Agreement No. HR00112590140 (to A.D.E., C.O.W., and I.J.F.), the Welch Foundation grant F-1808 (to I.J.F.), and the College of Natural Sciences Catalyst Award for seed funding. Any opinions, findings, conclusions, or recommendations expressed in this material are those of the author(s) and do not necessarily reflect the views of the Defense Advanced Research Projects Agency (DARPA). Approved for public release; distribution is unlimited. Mass photometry was performed using shared instrumentation in the Department of Chemistry at The University of Texas at Austin. We thank Axel Brilot and Raymond Welch at the Sauer Structural Biology Laboratory at UT Austin for cryo-EM assistance.

## References

1. Knott, G. J. & Doudna, J. A. CRISPR-Cas guides the future of genetic engineering. Science 361, 866–869 (2018).

2. Wang, J. Y. & Doudna, J. A. CRISPR technology: A decade of genome editing is only the beginning. Science 379, eadd8643 (2023).

3. Karvelis, T. et al. PAM recognition by miniature CRISPR-Cas12f nucleases triggers programmable double-stranded DNA target cleavage. Nucleic Acids Res. 48, 5016–5023 (2020).

4. Wu, Z. et al. Programmed genome editing by a miniature CRISPR-Cas12f nuclease. Nat. Chem. Biol. 17, 1132–1138 (2021).

5. Kim, D. Y. et al. Efficient CRISPR editing with a hypercompact Cas12f1 and engineered guide RNAs delivered by adeno-associated virus. Nat. Biotechnol. 40, 94–102 (2022).

6. Takeda, S. N. et al. Structure of the miniature type V-F CRISPR-Cas effector enzyme. Mol. Cell 81, 558–570.e3 (2021).

7. Xiao, R., Li, Z., Wang, S., Han, R. & Chang, L. Structural basis for substrate recognition and cleavage by the dimerization-dependent CRISPR-Cas12f nuclease. Nucleic Acids Res. 49, 4120–4128 (2021).

8. Bondy-Denomy, J., Pawluk, A., Maxwell, K. L. & Davidson, A. R. Bacteriophage genes that inactivate the CRISPR/Cas bacterial immune system. Nature 493, 429–432 (2013).

9. Pawluk, A., Davidson, A. R. & Maxwell, K. L. Anti-CRISPR: discovery, mechanism and function. Nat. Rev. Microbiol. 16, 12–17 (2018).

10. Marino, N. D., Pinilla-Redondo, R., Csörgő, B. & Bondy-Denomy, J. Anti-CRISPR protein applications: natural brakes for CRISPR-Cas technologies. Nat. Methods 17, 471–479 (2020).

11. Kraus, C. & Sontheimer, E. J. Applications of Anti-CRISPR Proteins in Genome Editing and Biotechnology. J. Mol. Biol. 435, 168120 (2023).

12. Bubeck, F. et al. Engineered anti-CRISPR proteins for optogenetic control of CRISPR-Cas9. Nat. Methods 15, 924–927 (2018).

13. Lee, J. et al. Tissue-restricted genome editing in vivo specified by microRNA-repressible anti-CRISPR proteins. RNA 25, 1421–1431 (2019).

14. Nakamura, M. et al. Anti-CRISPR-mediated control of gene editing and synthetic circuits in eukaryotic cells. Nat. Commun. 10, 194 (2019).

15. Taxiarchi, C. et al. A genetically encoded anti-CRISPR protein constrains gene drive spread and prevents population suppression. Nat. Commun. 12, 3977 (2021).

16. Mayo-Muñoz, D., Pinilla-Redondo, R., Camara-Wilpert, S., Birkholz, N. & Fineran, P. C. Inhibitors of bacterial immune systems: discovery, mechanisms and applications. Nat. Rev. Genet. 25, 237–254 (2024).

17. Guan, K. et al. Comparative characterization of Cas12f orthologs reveals mechanistic features underlying enhanced genome editing efficiency. Nat. Struct. Mol. Biol. 33, 756–767 (2026).

18. Dong, D. et al. Structural basis of CRISPR-SpyCas9 inhibition by an anti-CRISPR protein. Nature 546, 436–439 (2017).

19. Thavalingam, A. et al. Inhibition of CRISPR-Cas9 ribonucleoprotein complex assembly by anti-CRISPR AcrIIC2. Nat. Commun. 10, 2806 (2019).

20. Harrington, L. B. et al. A Broad-Spectrum Inhibitor of CRISPR-Cas9. Cell 170, 1224–1233.e15 (2017).

21. Pacesa, M. et al. One-shot design of functional protein binders with BindCraft. Nature 646, 483–492 (2025).

22. Evans, R., et al. Protein complex prediction with AlphaFold-Multimer. *bioRxiv*. Preprint. 10.1101/2021.10.04.463034 (2021).

23. Abramson, J. et al. Accurate structure prediction of biomolecular interactions with AlphaFold 3. Nature 630, 493–500 (2024).

24. Forsberg, K. J. et al. Functional metagenomics-guided discovery of potent Cas9 inhibitors in the human microbiome. eLife 8, e46540 (2019).

25. Dillard, K. E. et al. Mechanism of Cas9 inhibition by AcrIIA11. Nucleic Acids Res. 53, gkaf318 (2025).

26. Hino, T. et al. An AsCas12f-based compact genome-editing tool derived by deep mutational scanning and structural analysis. Cell 186, 4920–4935.e23 (2023).

27. Lima, T. E. et al. De Novo-Designed Miniprotein Inhibits the Enzymatic Activity of the SARS-CoV-2 Main Protease. J. Chem. Inf. Model. 65, 11314–11325 (2025).

28. Yang, R. et al. De novo design of protein binders that target DELE1 to inhibit the mitochondrial stress response. eLife 15. Reviewed preprint, RP111905. 10.7554/eLife.111905.1 (2026).

29. Butcher, J. et al. Atomic functional site scaffolding in biopolymers with RFdiffusion3. Science 394, eaeh2982 (2026).

30. Liu, B. et al. Design of high-specificity binders for peptide-MHC-I complexes. Science 389, 386–391 (2025).

31. Kong, X. et al. Engineered CRISPR-OsCas12f1 and RhCas12f1 with robust activities and expanded target range for genome editing. Nat. Commun. 14, 2046 (2023).

32. Jiang, K. et al. Rapid in silico directed evolution by a protein language model with EVOLVEpro. Science 387, eadr6006 (2025).

33. Ullah, N. et al. Comparative Analysis and Phylogenetic Insights of Cas14-Homology Proteins in Bacteria and Archaea. Genes 14, 1911 (2023).

34. Marino, N. D. et al. Discovery of widespread type I and type V CRISPR-Cas inhibitors. Science 362, 240–242 (2018).

35. Salentin, S., Schreiber, S., Haupt, V. J., Adasme, M. F. & Schroeder, M. PLIP: fully automated protein-ligand interaction profiler. Nucleic Acids Res. 43, W443–W447 (2015).

36. Ren, C. & Bao, Z. Assessment of Miniature AsCas12f1 Variants for Gene Editing and Activation. Biotechnol. Bioeng. 122, 1590–1597 (2025).

37. Oostindie, S. C., Lazar, G. A., Schuurman, J. & Parren, P. W. H. I. Avidity in antibody effector functions and biotherapeutic drug design. Nat. Rev. Drug Discov. 21, 715–735 (2022).

38. Koenig, P.-A., et al. Structure-guided multivalent nanobodies block SARS-CoV-2 infection and suppress mutational escape. Science 371, eabe6230 (2021).

39. Mathony, J. et al. Computational design of anti-CRISPR proteins with improved inhibition potency. Nat. Chem. Biol. 16, 725–730 (2020).

40. Watson, J. L. et al. De novo design of protein structure and function with RFdiffusion. Nature 620, 1089–1100 (2023).

41. Dauparas, J. et al. Robust deep learning-based protein sequence design using ProteinMPNN. Science 378, 49–56 (2022).

42. Cao, L. et al. Design of protein-binding proteins from the target structure alone. Nature 605, 551–560 (2022).

43. Taveneau, C., et al. De novo design of potent CRISPR-Cas13 inhibitors. Nat. Chem. Biol. In press. 10.1038/s41589-025-02136-3 (2026).

44. Park, J.-C. et al. AI-generated MLH1 small binder improves prime editing efficiency. Cell 188, 5831–5846.e21 (2025).

45. Li, M. et al. Design of miniprotein inhibitors targeting complement C9 to block membrane attack complex assembly. Nat. Commun. 17, 3827 (2026).

46. Shannon, C. E. A Mathematical Theory of Communication. Bell Syst. Tech. J. 27, 379–423 (1948).

47. Chang, D. H. et al. Designing de-novo proteins with low host-cell toxicity through protein language model screening. bioRxiv. Preprint. 10.64898/2026.12.04.771467 (2026).

48. Corley, N. et al. Accelerating biomolecular modeling with AtomWorks and RF3. *bioRxiv.* Preprint. 10.1101/2025.08.14.670328 (2025).

49. Love, M. I., Huber, W. & Anders, S. Moderated estimation of fold change and dispersion for RNA-seq data with DESeq2. Genome Biol. 15, 550 (2014).

50. Zhu, A., Ibrahim, J. G. & Love, M. I. Heavy-tailed prior distributions for sequence count data: removing the noise and preserving large differences. Bioinformatics 35, 2084–2092 (2019).

51. Waskom, M. L. seaborn: statistical data visualization. J. Open Source Softw. 6, 3021 (2021).

52. Katoh, K. & Standley, D. M. MAFFT multiple sequence alignment software version 7: improvements in performance and usability. Mol. Biol. Evol. 30, 772–780 (2013).

53. Price, M. N., Dehal, P. S. & Arkin, A. P. FastTree 2 – approximately maximum-likelihood trees for large alignments. PLoS ONE 5, e9490 (2010).

54. Mastronarde, D. N. Automated electron microscope tomography using robust prediction of specimen movements. J. Struct. Biol. 152, 36–51 (2005).

55. Punjani, A., Rubinstein, J. L., Fleet, D. J. & Brubaker, M. A. cryoSPARC: algorithms for rapid unsupervised cryo-EM structure determination. Nat. Methods 14, 290–296 (2017).

56. Bepler, T. et al. Positive-unlabeled convolutional neural networks for particle picking in cryo-electron micrographs. Nat. Methods 16, 1153–1160 (2019).

57. Andrews, S. FastQC: a quality control tool for high throughput sequence data 2010. https://www.bioinformatics.babraham.ac.uk/projects/fastqc/.

58. Martin, M. Cutadapt removes adapter sequences from high-throughput sequencing reads. EMBnet J. 17, 10–12 (2011).

59. Li, H. Minimap2: pairwise alignment for nucleotide sequences. Bioinformatics 34, 3094–3100 (2018).

60. Danecek, P. et al. Twelve years of SAMtools and BCFtools. GigaScience 10, giab008 (2021).

61. Schneider, C. A., Rasband, W. S. & Eliceiri, K. W. NIH Image to ImageJ: 25 years of image analysis. Nat. Methods 9, 671–675 (2012).

62. Sonn-Segev, A. et al. Quantifying the heterogeneity of macromolecular machines by mass photometry. Nat. Commun. 11, 1772 (2020).

63. Matreyek, K. A., Stephany, J. J., Chiasson, M. A., Hasle, N. & Fowler, D. M. An improved platform for functional assessment of large protein libraries in mammalian cells. Nucleic Acids Res. 48, e1 (2020).

64. Uphoff, C. C. & Drexler, H. G. Detection of Mycoplasma Contamination in Cell Cultures. Curr. Protoc. Mol. Biol. 106, 28.4.1–28.4.14 (2014).

