## Supplement for "De novo design and potentiation of anti-CRISPRs across the hypercompact Cas12f family"

### Supplementary Information for:
### De novo design and potentiation of anti-CRISPRs across the hypercompact Cas12f family


Do-Wook Kim[1], Chien-Hui Ma[1], Kaoling Guan[1], Morgan L. Handojo[2], Douglas H. Chang[1], Kaci L. Erwin[1], Hongshan Zhang[1], Paola Carneiro[1], David W. Taylor[1,3,4], Claus O. Wilke[2], Andrew D. Ellington[1,3,*], and Ilya J. Finkelstein[1,3,*]

[1] *Department of Molecular Biosciences, University of Texas at Austin, Austin, TX, 78712, USA*
[2] *Department of Integrative Biology, University of Texas at Austin, Austin, TX, 78712, USA*
[3] *Center for Systems and Synthetic Biology, University of Texas at Austin, Austin, TX, 78712, USA*
[4] *LIVESTRONG Cancer Institutes, Dell Medical School, University of Texas at Austin, Austin, TX, 78712, USA*
[*] *Correspondence: ellingtonlab@gmail.com, ilya@finkelsteinlab.org*

### Table of Contents

#### Supplementary Figures


**Supplementary Figure 1.** BindCraft design campaign against four AsCas12f surfaces ... 3
**Supplementary Figure 2.** Purification of the AsCas12f–SynAcrVF-1-13 complex by size-exclusion chromatography ... 4
**Supplementary Figure 3.** Cryo-EM data processing workflow ... 5
**Supplementary Figure 4.** Alanine scanning of the SynAcrVF-1-13 binding interface ... 6
**Supplementary Figure 5.** *In vitro* cleavage assay of bivalent SynAcrs ... 7
**Supplementary Figure 6.** Predicted geometry of AS2B-69 on the AsCas12f REC dimer ... 8
**Supplementary Figure 7.** Secondary binders provided little or no protection when expressed alone ... 9
**Supplementary Figure 8.** Specificity of SynAcrs against RhCas12f and epPsaCas12f ... 10
**Supplementary Figure 9.** An additional loop occludes the predicted epPsaCas12f REC interface ... 11
**Supplementary Figure 10.** Individual validation of RhCas12f- and epPsaCas12f-targeting SynAcrs ... 12
**Supplementary Figure 11.** Cell-free validation of Cas12f inhibition by SynAcr candidates ... 13
**Supplementary Figure 12.** Stringent selection of the RhCas12f bivalent fusion library ... 14
**Supplementary Figure 13.** Individual validation and predicted geometry of selected RhCas12f-targeting bivalent SynAcrs ... 15
**Supplementary Figure 14.** Specificity of SynAcrs against AsCas12f, SpCas9, and LbCas12a ... 16
**Supplementary Figure 15.** PLIP contact analysis of SynAcr–Cas12f interfaces ... 17
**Supplementary Figure 16.** Effects of SynAcrs on Cas12f-mediated gene editing in mammalian cells ... 18


#### Supplementary Tables


**Supplementary Table 1.** DNA oligonucleotides used in this study ... 19
**Supplementary Table 2.** Predicted interfaces of SynAcr–Cas12f complexes ... 20
**Supplementary Table 3.** Cryo-EM data collection, refinement and validation statistics ... 21


#### Supplementary Data


**Supplementary Data 1.** Plasmids used in this study. Provided as a separate spreadsheet file.
**Supplementary Data 2.** RNA sequences used in this study. Provided as a separate spreadsheet file.

**Supplementary References** ... 22

### Supplementary Figures

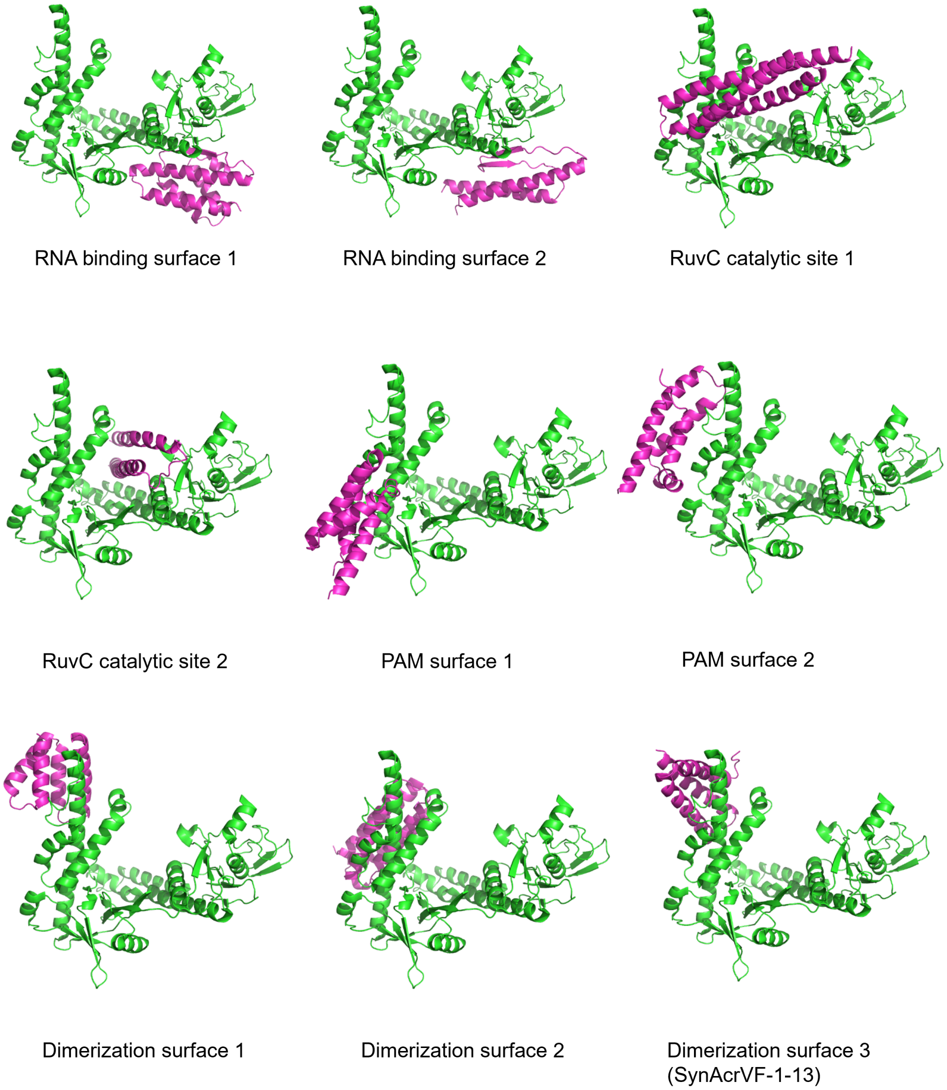


**Supplementary Figure 1: BindCraft design campaign against four AsCas12f surfaces.** Representative BindCraft-designed binders (magenta) docked onto the AsCas12f monomer (green) across the four targeted regions, with the number of candidate designs that passed the computational filters given for each: sgRNA-binding surfaces (RNA binding surface 1 and 2; 11 designs), RuvC catalytic region (RuvC catalytic site 1 and 2; 9 designs), PAM-interacting surface (PAM surface 1 and 2; 3 designs), and the REC–REC dimerization interface (Dimerization surface 1–3; 121 designs, including the validated hit SynAcrVF-1-13 in Dimerization surface 3). Forty candidates spanning all four classes were selected for synthesis and pooled screening [1].

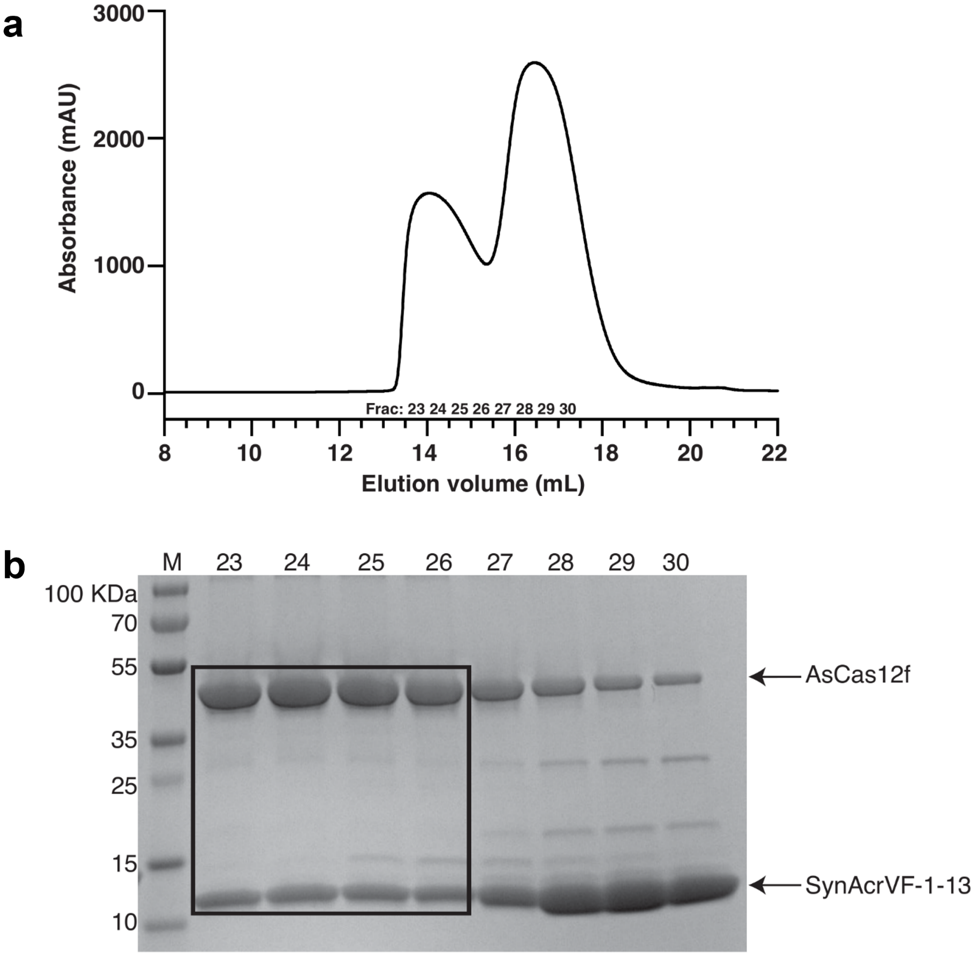


**Supplementary Figure 2: Purification of the AsCas12f–SynAcrVF-1-13 complex by size-exclusion chromatography.** (a) Size-exclusion chromatography (SEC) elution profile of the assembled AsCas12f–SynAcrVF-1-13 complex on a Superdex 200 Increase 10/300 column. (b) SDS–PAGE analysis of peak fractions 23–30 (M, molecular-weight marker). Fractions 23–26 (boxed in black), containing co-eluting AsCas12f and SynAcrVF-1-13, were pooled for cryo-EM analysis.

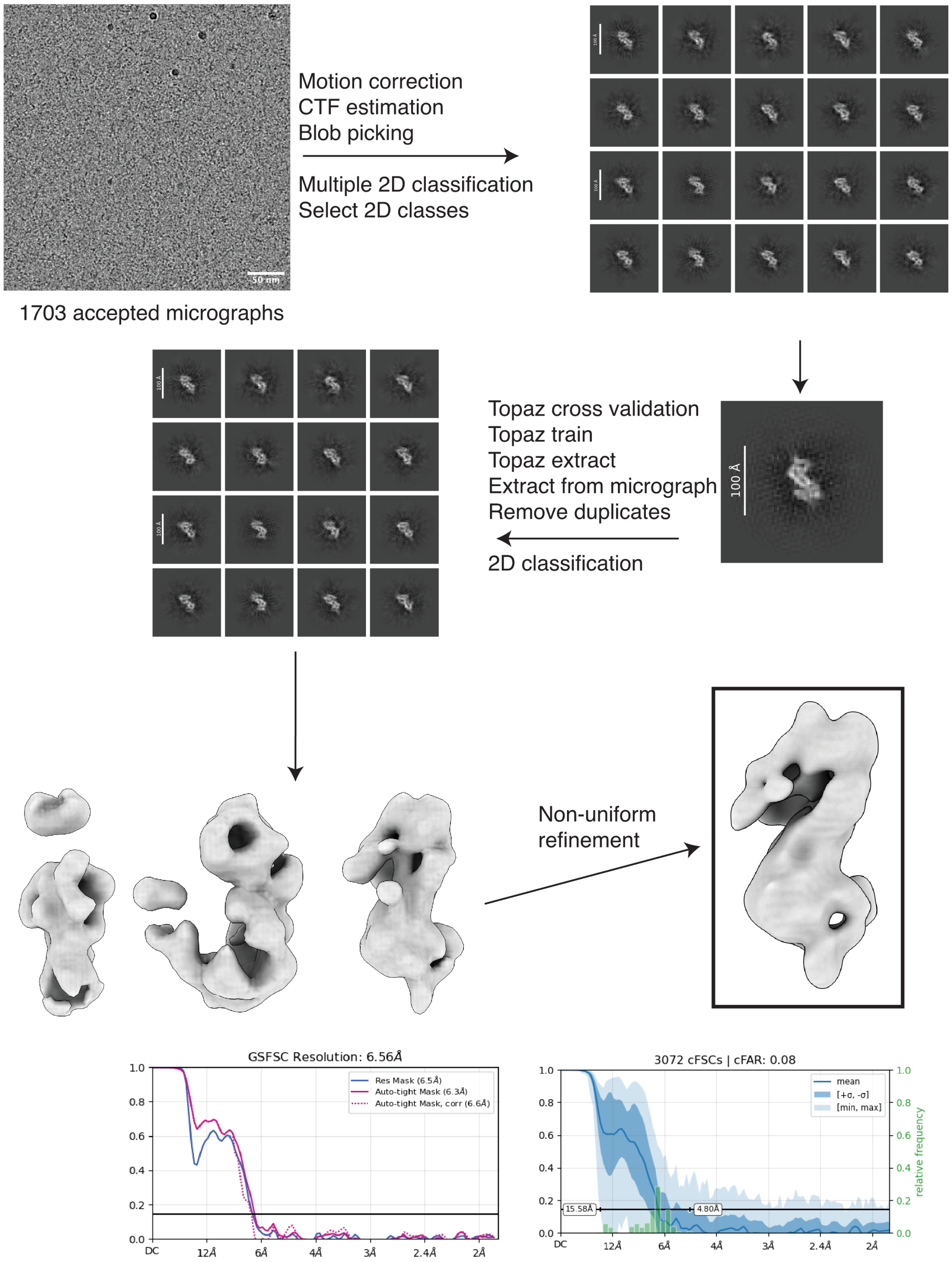


**Supplementary Figure 3: Cryo-EM data processing workflow.** The map selected for structural fitting is outlined in black. The gold-standard Fourier shell correlation (FSC) curve reports resolution at FSC = 0.143, and the conical FSC (cFSC) plot reports the directional resolution range.

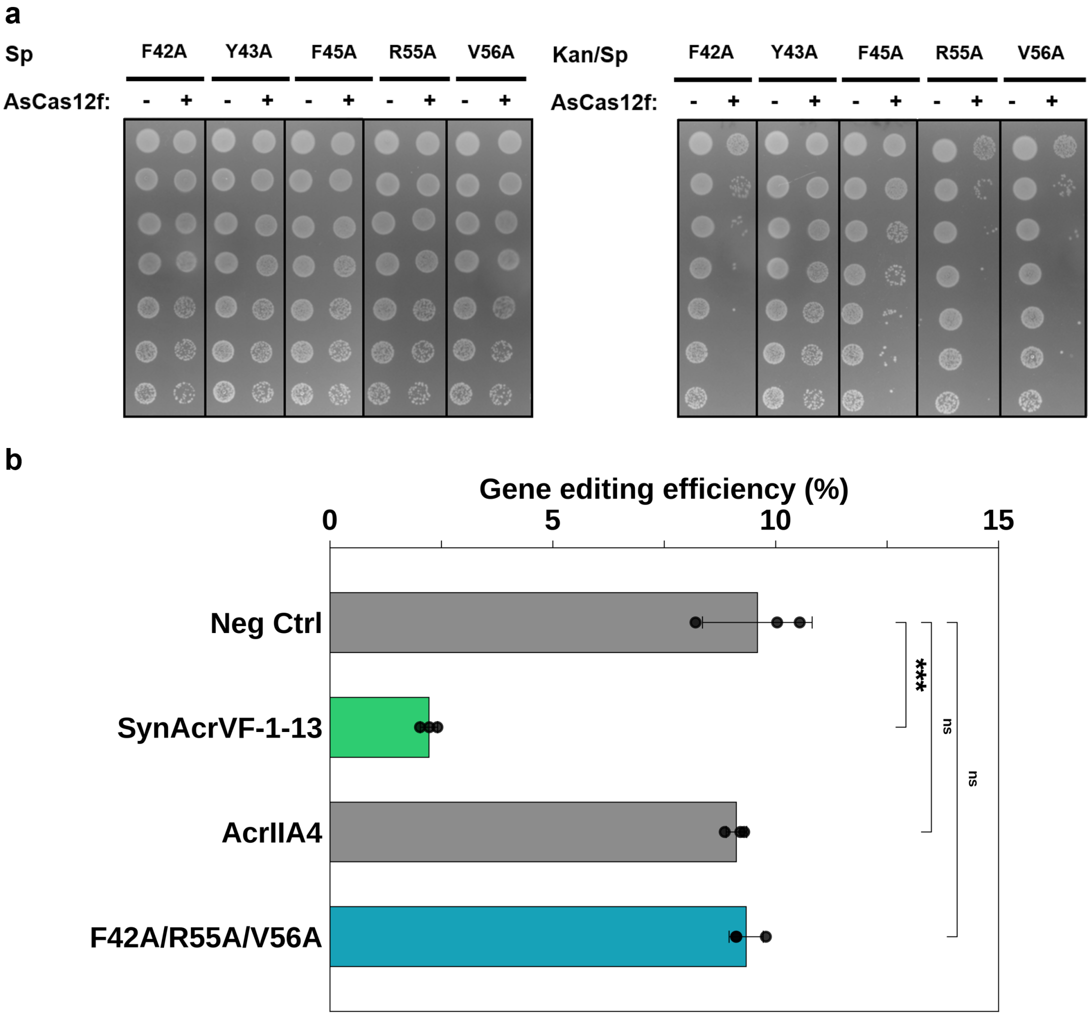



**Supplementary Figure 4: Alanine scanning of the SynAcrVF-1-13 binding interface.** (a) Serial dilution plating of the five SynAcrVF-1-13 alanine variants (F42A, Y43A, F45A, R55A, and V56A) on spectinomycin (Sp) and kanamycin/spectinomycin (Kan/Sp) agar with (+) and without (–) arabinose induction of AsCas12f, supporting the quantification in **Fig. 2e** (wild-type SynAcrVF-1-13 plating is shown in **Fig. 1e**). (b) The triple alanine variant SynAcrVF-1-13(F42A/R55A/V56A), which combines the three substitutions that each abolished inhibition on their own (**Fig. 2e**), assayed for AsCas12f-HKRA editing in HEK293T cells in an independent repeat of the experiment in **Fig. 1g**. Neg Ctrl, empty vector; AcrIIA4, non-cognate Acr control. Bars show means $\pm$ s.d. Points represent independent transfections ($n = 3$). Each construct was compared with Neg Ctrl using a two-tailed unpaired *t*-test on untransformed percentages, as in **Fig. 1g**. ***$P < 0.001$; ns, not significant.

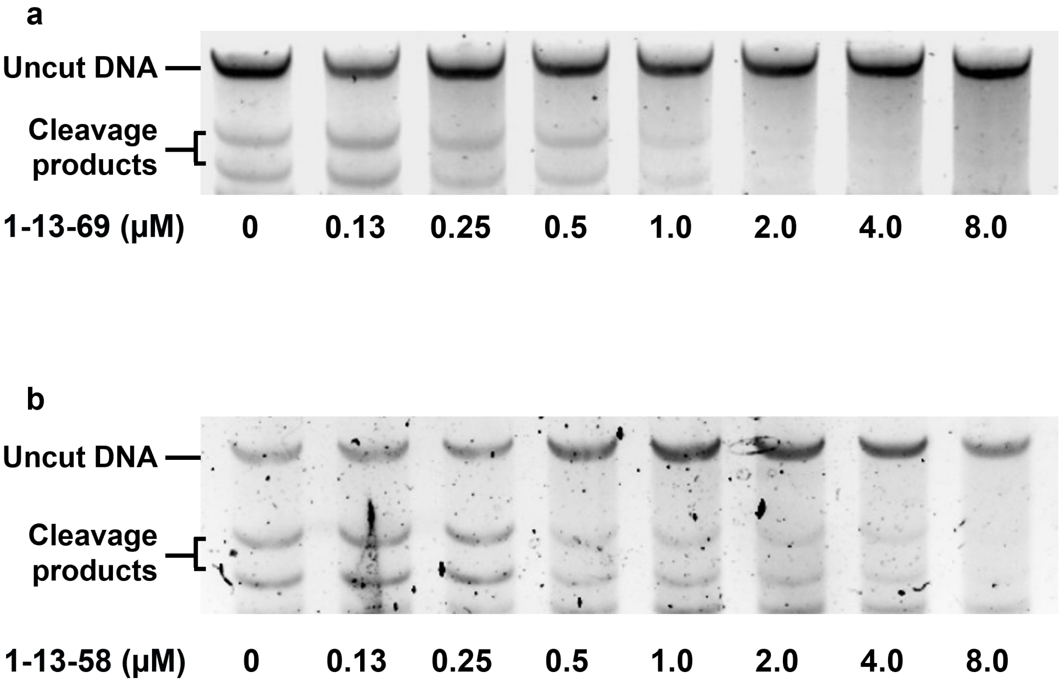


**Supplementary Figure 5: *In vitro* cleavage assay of bivalent SynAcrs.** A 3-kb linear dsDNA substrate was incubated with 500 nM AsCas12f, 500 nM sgRNA, and increasing concentrations of bivalent SynAcrs at 45 °C for 1 h. Representative agarose gels show dose-dependent inhibition by (a) SynAcrVF-1-13-69 and (b) SynAcrVF-1-13-58 across eight lanes: 0, 0.13, 0.25, 0.5, 1.0, 2.0, 4.0, and 8.0 µM SynAcr. Uncut substrate and cleavage products are indicated. Each gel image is cropped to the region spanning the uncut substrate and its cleavage products. Quantification and fitted $IC_{50}$ values are shown in **Fig. 3c**.

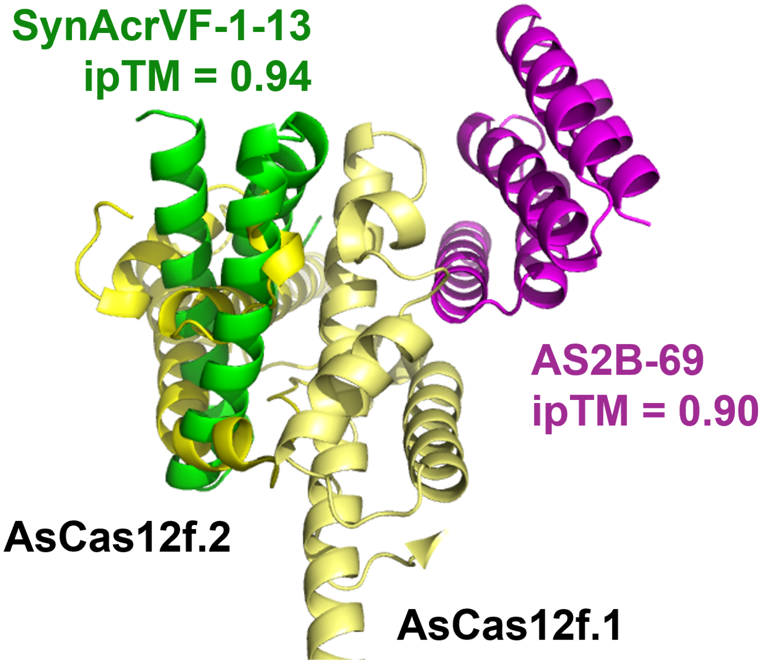


**Supplementary Figure 6: Predicted geometry of AS2B-69 on the AsCas12f REC dimer.** AS2B-69 was designed using RFdiffusion3 [2]. Superposition of the AlphaFold3-predicted ternary complex onto the AsCas12f REC homodimer (protomers AsCas12f.1 and AsCas12f.2, yellow). SynAcrVF-1-13 (green) occupies the dimerization interface and sterically clashes with the second protomer (AsCas12f.2), whereas the secondary binder AS2B-69 (magenta) engages an adjacent REC surface on AsCas12f.1 without clashing with AsCas12f.2, consistent with its inability to disrupt dimerization on its own.

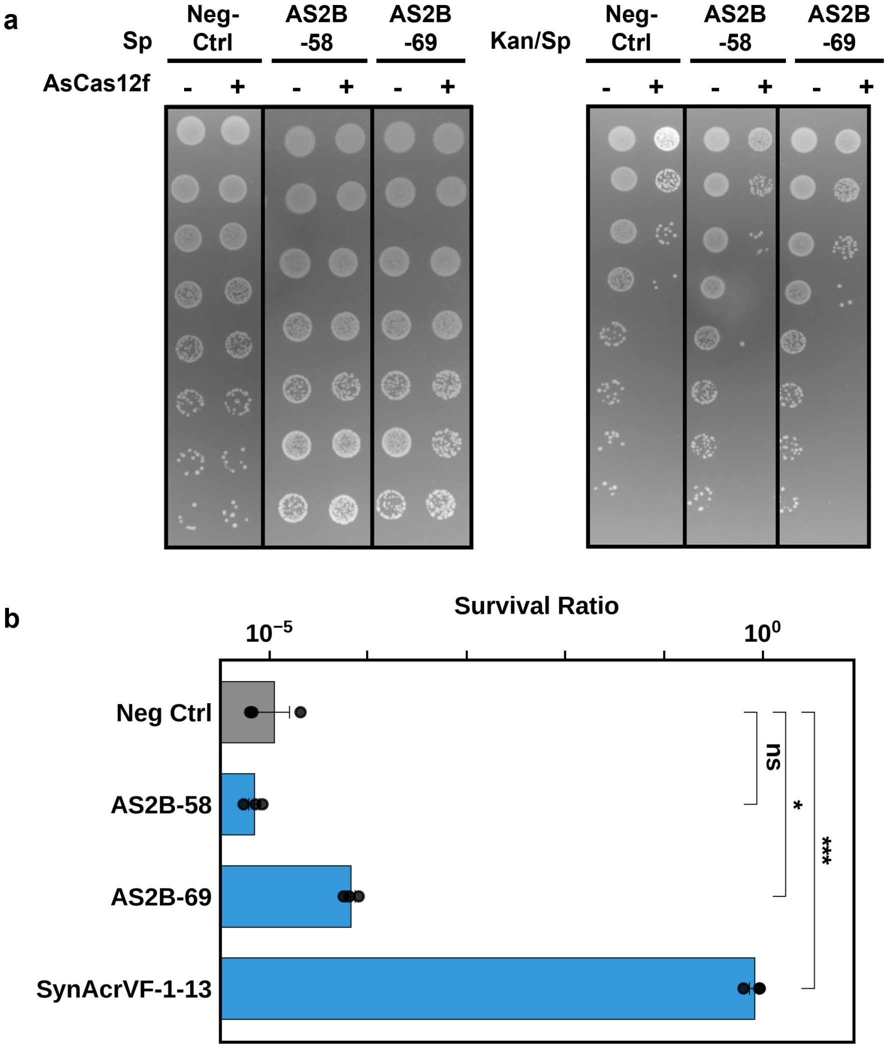



**Supplementary Figure 7: Secondary binders provided little or no protection when expressed alone.** (a) Serial dilution plating of the negative control (Neg Ctrl, pTarget-GFP), AS2B-58, and AS2B-69 on Sp and Kan/Sp agar with (+) and without (–) AsCas12f induction. (b) Quantification of survival ratios alongside the primary inhibitor SynAcrVF-1-13 as a positive control. Bars show geometric mean survival ratios $\pm$ s.e.m. Points represent independent colonies ($n = 3$). Each construct was compared with the negative control using a two-tailed unpaired *t*-test with Welch’s correction on $\log_{10}$-transformed survival ratios. *$P < 0.05$; ***$P < 0.001$; ns, not significant.

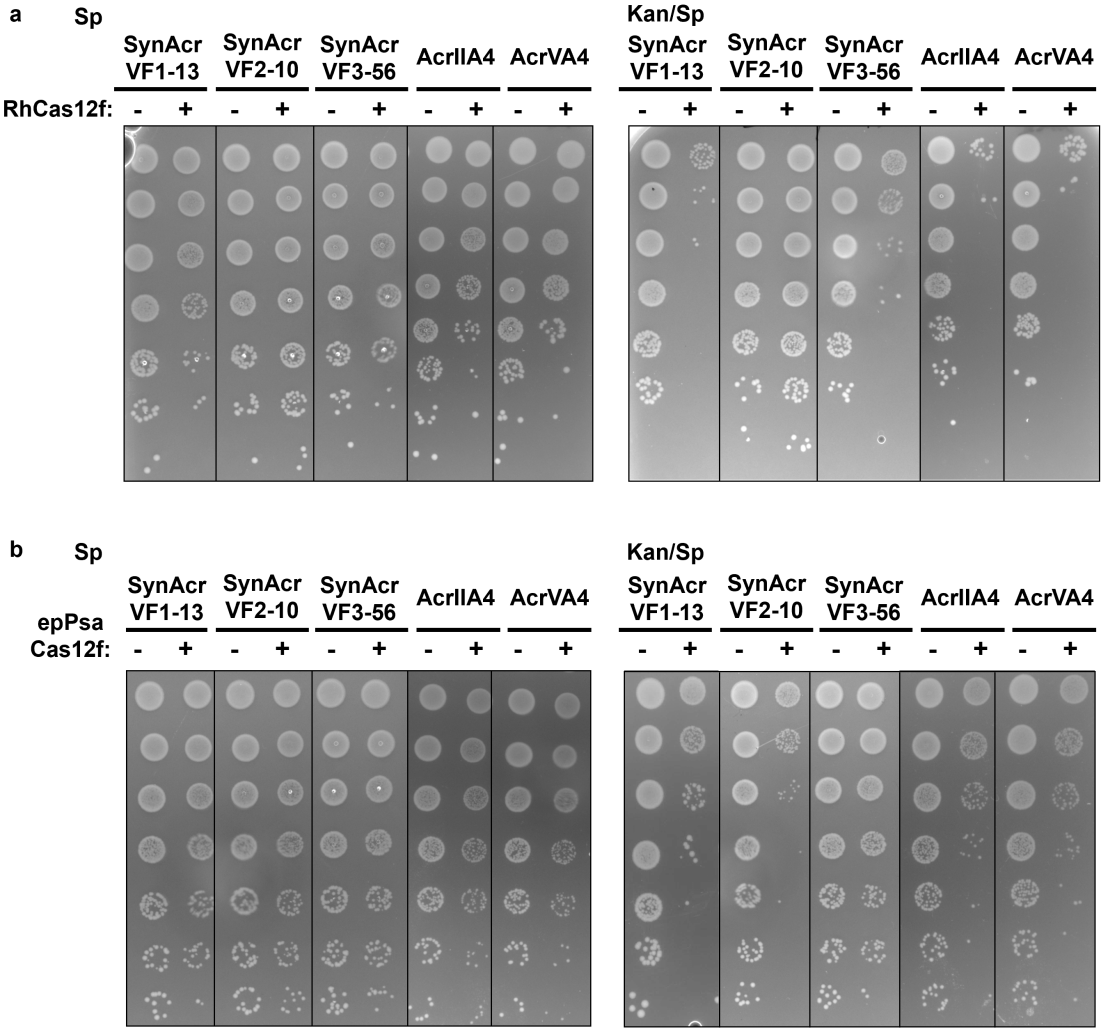


**Supplementary Figure 8: Specificity of SynAcrs against RhCas12f and epPsaCas12f.** Serial dilution plating in the bacterial plasmid interference assay testing SynAcrVF-1-13, SynAcrVF-2-10, and SynAcrVF-3-56, together with the natural Acr controls AcrIIA4 and AcrVA4, against (a) RhCas12f and (b) epPsaCas12f, supporting **Fig. 4e**. AcrIIA4 and AcrVA4 are cognate natural Acrs of SpCas9 and LbCas12a, respectively [3, 4]. For each nuclease, plating is shown on spectinomycin (Sp) and kanamycin/spectinomycin (Kan/Sp) agar, with (+) and without (–) nuclease induction.

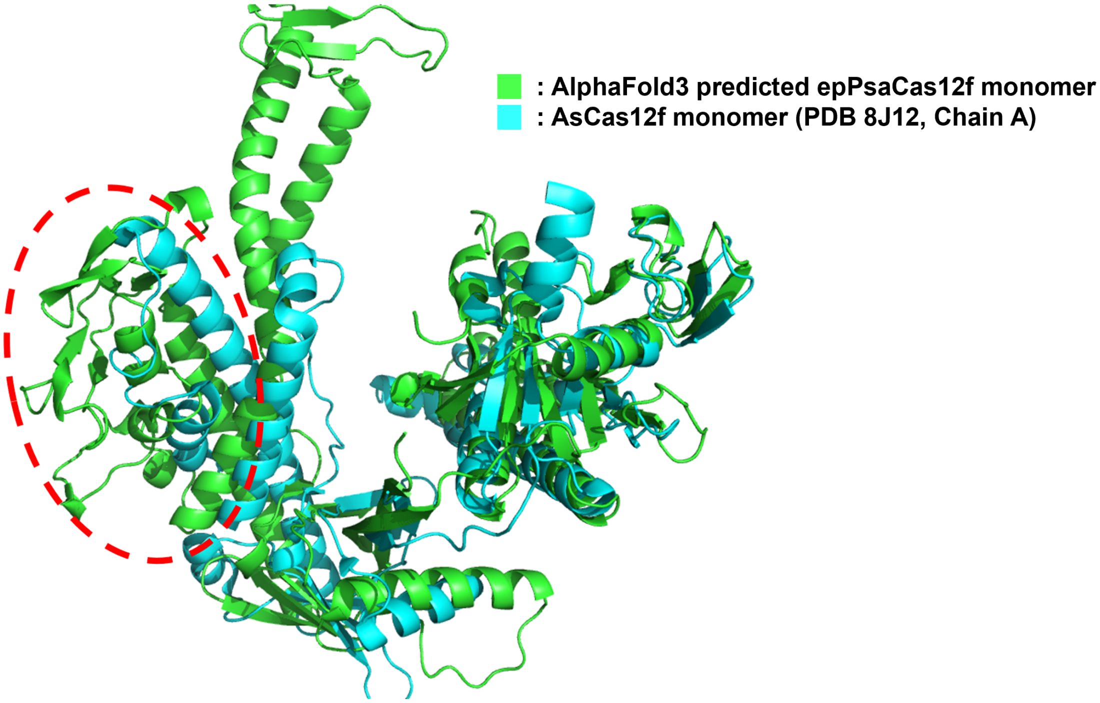



**Supplementary Figure 9: An additional loop occludes the predicted epPsaCas12f REC interface.** Structural superposition of the AlphaFold3-predicted epPsaCas12f monomer (green) with the experimental AsCas12f monomer (PDB 8J12, chain A, cyan). Consistent with the greater length of Cas12f2 proteins, epPsaCas12f contains an additional loop near the REC dimerization interface (red dashed oval) that is absent from AsCas12f and interrupts the continuity of the target surface.

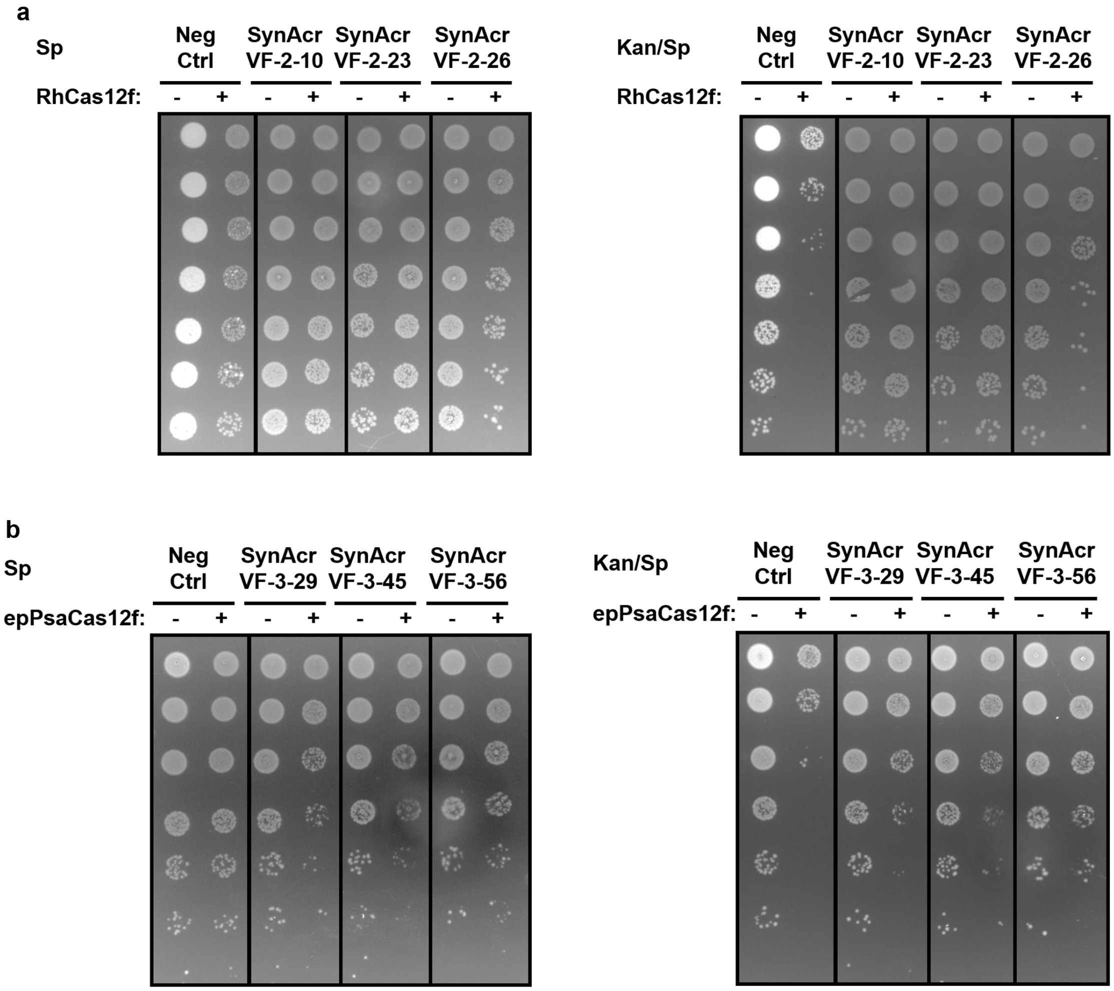


**Supplementary Figure 10: Individual validation of RhCas12f- and epPsaCas12f-targeting SynAcrs.** (a) Serial dilution plating for RhCas12f with the negative control (Neg Ctrl, pTarget-GFP), SynAcrVF-2-10, SynAcrVF-2-23, and SynAcrVF-2-26 on Sp and Kan/Sp agar with (+) and without (–) arabinose induction. (b) Serial dilution plating for epPsaCas12f with Neg Ctrl, SynAcrVF-3-29, SynAcrVF-3-45, and SynAcrVF-3-56 under the same readout, supporting the quantification in **Fig. 4d**.

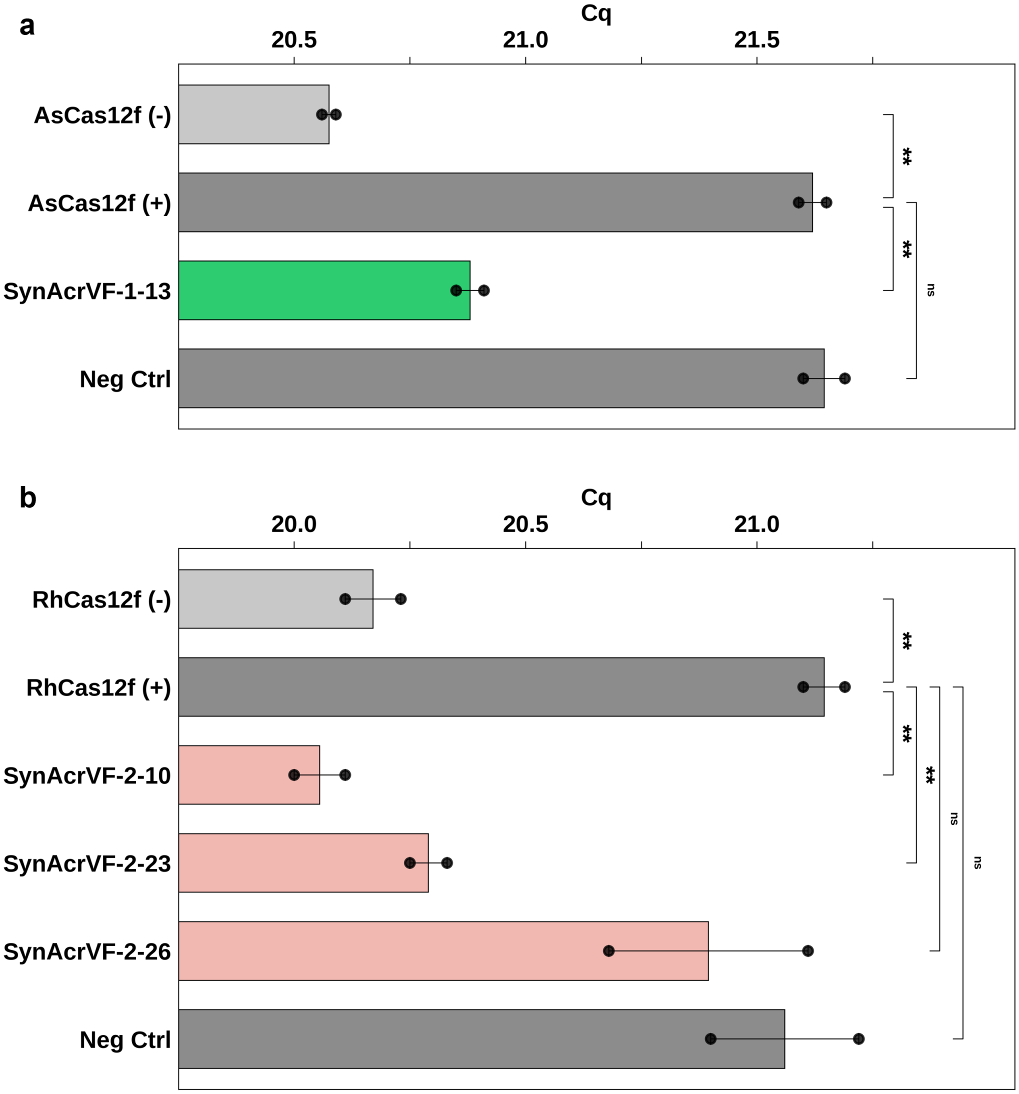


**Supplementary Figure 11: Cell-free validation of Cas12f inhibition by SynAcr candidates.** Cas12f, its cognate sgRNA, and each SynAcr candidate were expressed in separate IVTT reactions. The resulting products were combined for the cleavage assay, and residual intact target DNA was quantified by qPCR. Lower Cq values indicate more intact substrate and thus less cleavage. (a) AsCas12f tested with SynAcrVF-1-13. (b) RhCas12f tested with SynAcrVF-2-10, SynAcrVF-2-23, and SynAcrVF-2-26. Controls included a reaction without nuclease ($-$), an uninhibited control containing Cas12f and no Acr (labeled AsCas12f (+) in (a) and RhCas12f (+) in (b)), and a reaction containing Cas12f and the negative-control protein AcrIIA4 (Neg Ctrl). Each point represents an independently prepared IVTT reaction mixture ($n = 2$), each quantified by qPCR. Bars show the mean Cq, and error bars indicate the s.e.m. All bracketed comparisons were made against the uninhibited control in the same panel using two-tailed unpaired Welch's *t*-tests on raw Cq values without adjustment for multiple comparisons. $^{**}P < 0.01$; ns, not significant.

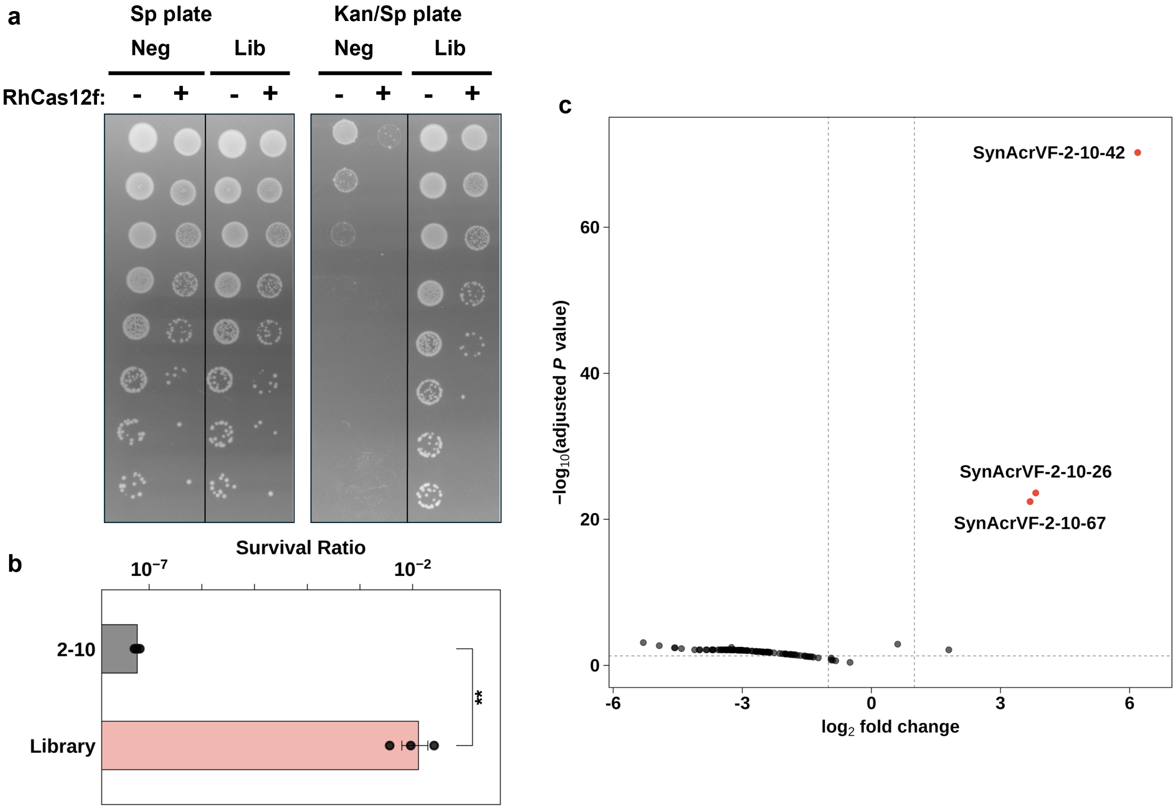


**Supplementary Figure 12: Stringent selection of the RhCas12f bivalent fusion library.** (a) Serial dilution plating of parental monovalent SynAcrVF-2-10 (Neg) and the 118-member bivalent fusion library (Lib) on Sp and Kan/Sp agar with (+) and without (–) RhCas12f induction under stringent selection conditions. (b) Survival ratio quantification comparing parental SynAcrVF-2-10 (2-10) with the pooled library. (c) Volcano plot of differential abundance (DESeq2, as in **Fig. 1d**), highlighting the three enriched bivalent candidates SynAcrVF-2-10-42, SynAcrVF-2-10-26, and SynAcrVF-2-10-67. Bars in (b) show geometric mean survival ratios $\pm$ s.e.m. Points represent independent colonies ($n = 3$). The library was compared with the parental SynAcrVF-2-10 using a two-tailed unpaired *t*-test with Welch's correction on $\log_{10}$-transformed survival ratios. **$P < 0.01$.

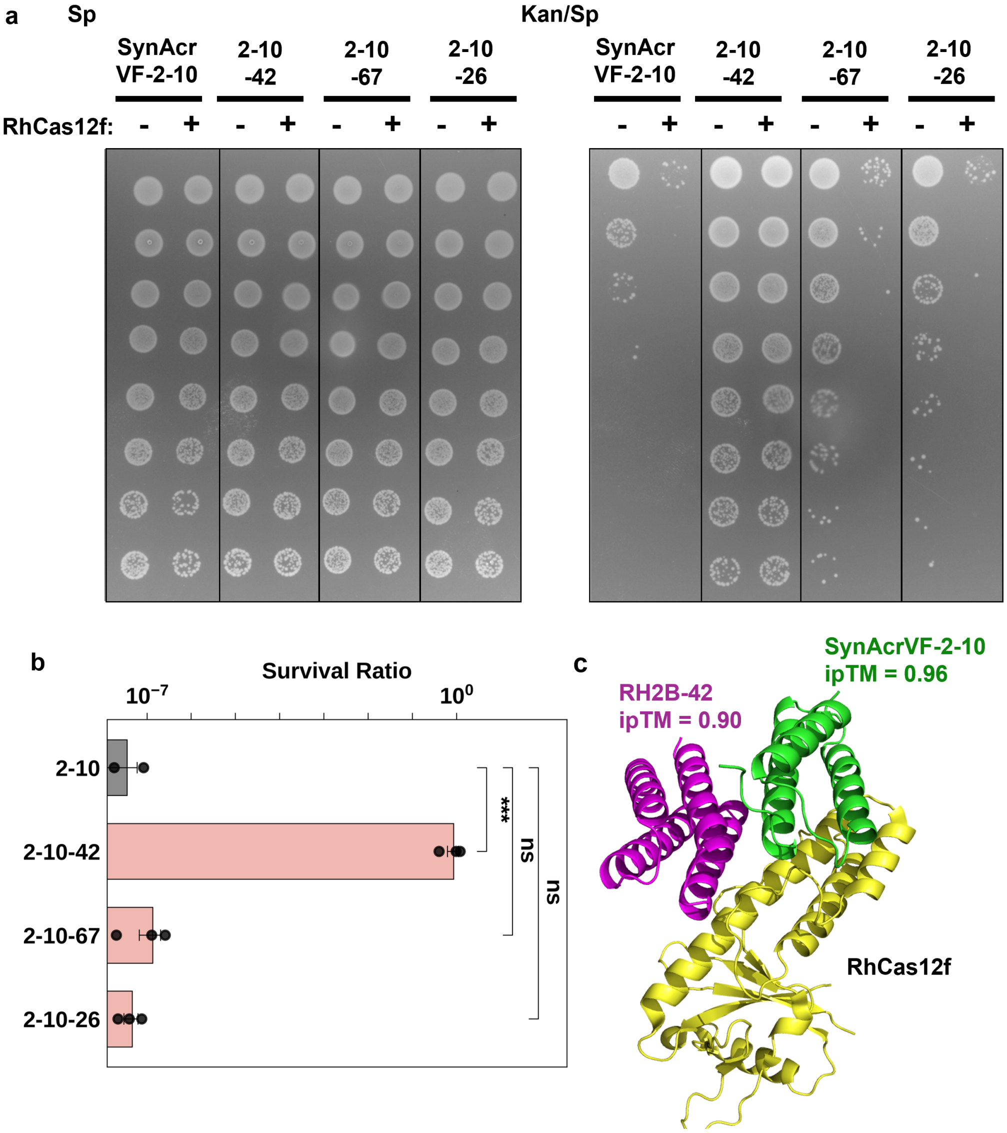



**Supplementary Figure 13: Individual validation and predicted geometry of selected RhCas12f-targeting bivalent SynAcrs.** (a) Serial dilution plating of parental monovalent SynAcrVF-2-10 and the three enriched bivalent fusions (2-10-42, 2-10-67, and 2-10-26) on Sp and Kan/Sp agar with (+) and without (–) RhCas12f induction under stringent selection conditions. (b) Survival ratio quantification confirming strong rescue by SynAcrVF-2-10-42. (c) RoseTTAFold3-predicted ternary complex of the RhCas12f REC domain (yellow), primary binder SynAcrVF-2-10 (green), and secondary binder RH2B-42 (magenta), showing RH2B-42 contacting a composite surface formed by RhCas12f and SynAcrVF-2-10. RoseTTAFold3 does not report per-chain-pair ipTM; the values in (c) were estimated from the model's predicted aligned error matrix as described [5] (**Supplementary Table 2**). Bars in (b) show geometric mean survival ratios $\pm$ s.e.m. Points represent independent colonies ($n = 3$). Each bivalent fusion was compared with the parental SynAcrVF-2-10 using a two-tailed unpaired *t*-test with Welch's correction on $\log_{10}$-transformed survival ratios. ***$P < 0.001$; ns, not significant.

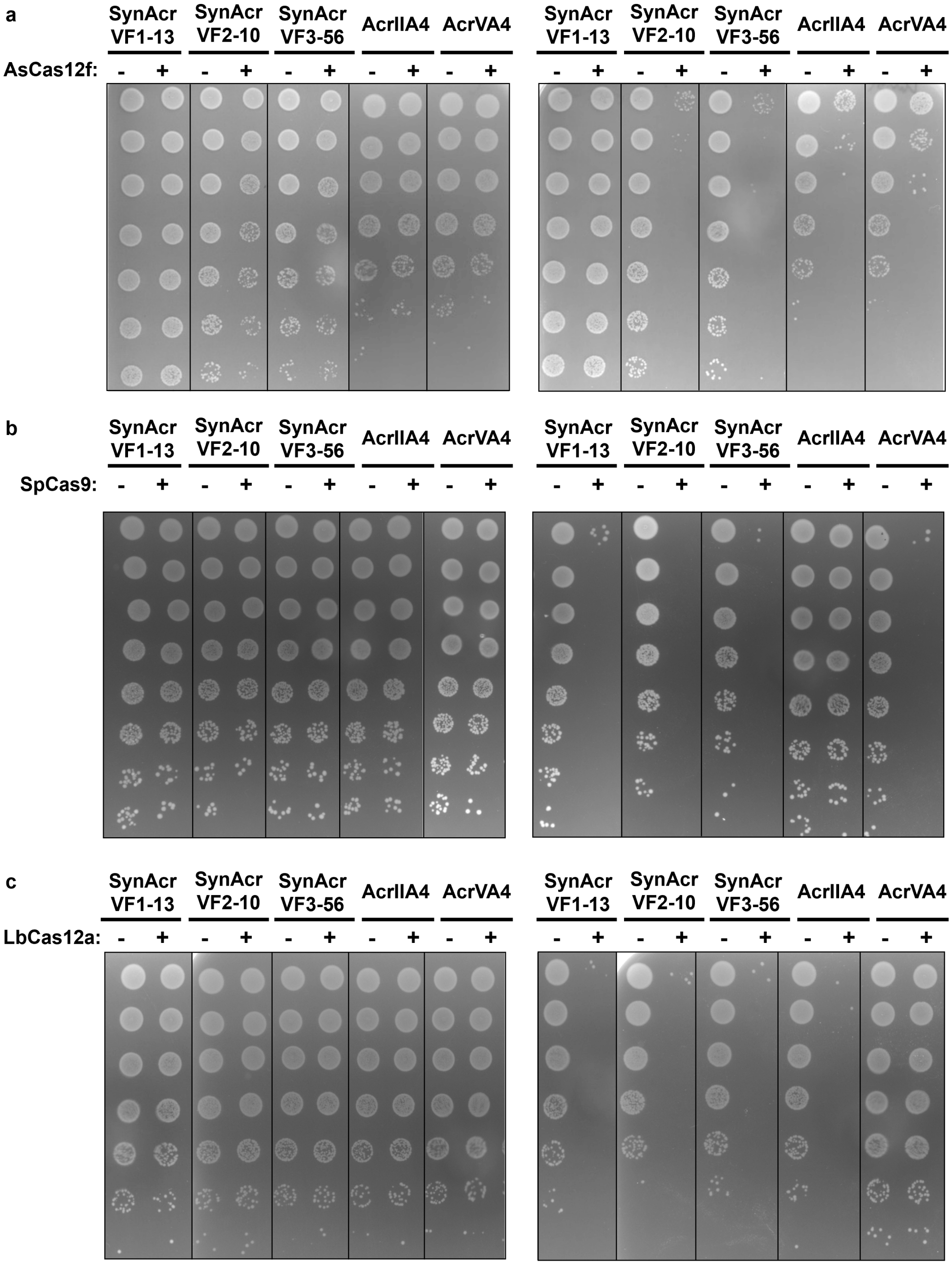



**Supplementary Figure 14: Specificity of SynAcrs against AsCas12f, SpCas9, and LbCas12a.** Serial dilution plating in the bacterial plasmid interference assay testing SynAcrVF-1-13, SynAcrVF-2-10, and SynAcrVF-3-56, together with the natural Acr controls AcrIIA4 and AcrVA4, against (a) AsCas12f, (b) SpCas9, and (c) LbCas12a, supporting **Fig. 4e**. AcrIIA4 and AcrVA4 are cognate natural Acrs of SpCas9 and LbCas12a, respectively [3, 4]. Each Acr was plated as the same dilution series on two selections: spectinomycin (Sp), which reports total transformants and on which all strains grow, and kanamycin/spectinomycin (Kan/Sp), which additionally selects for retention of the target plasmid and on which only a protected strain grows. Both are shown for every Acr, with (+) and without (–) nuclease induction, in the same arrangement as the labeled panels of **Supplementary Figure 8**.

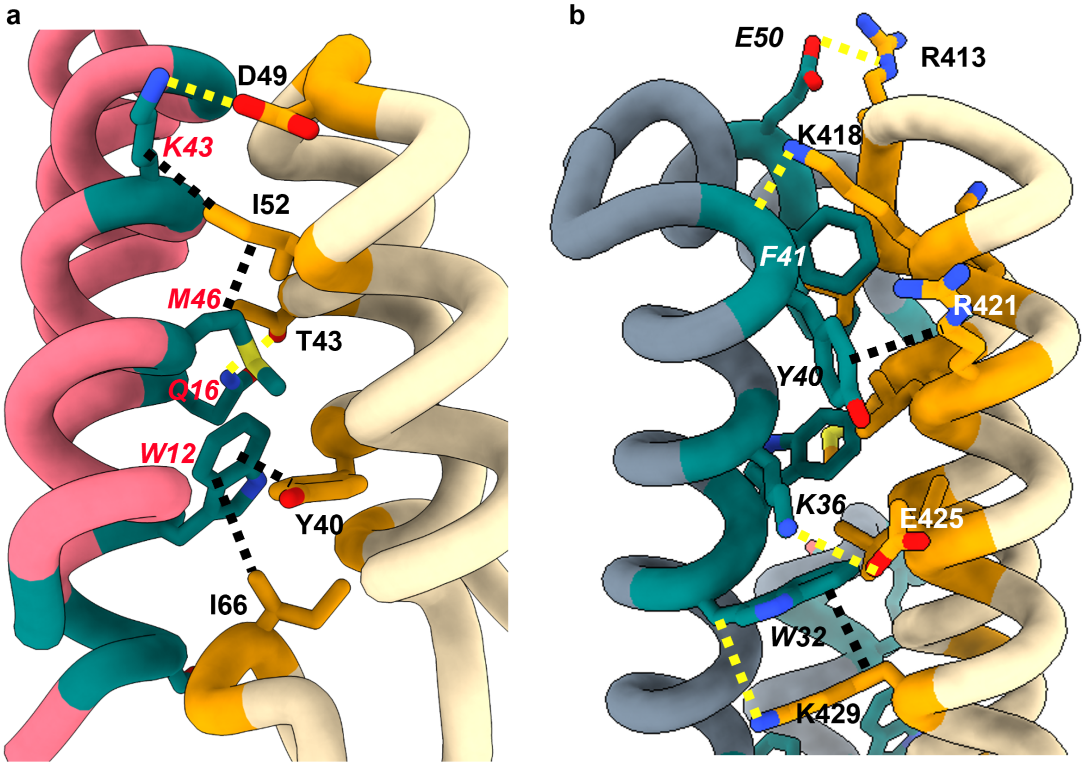


**Supplementary Figure 15: PLIP contact analysis of SynAcr–Cas12f interfaces.** (a) Predicted interface between SynAcrVF-2-10 (pink/teal; labeled residues W12, Q16, K43, and M46) and the RhCas12f REC dimerization interface (cream/orange; labeled residues Y40, T43, D49, I52, and I66) [6]. (b) Predicted interface between SynAcrVF-3-56 (slate/teal; labeled residues W32, Y40, F41, E50, and K36) and the epPsaCas12f RuvC dimerization interface (cream/orange; labeled residues R413, K418, R421, E425, and K429). Residue labels are italic for the SynAcr and upright for the Cas12f target; Y40 therefore denotes a RhCas12f residue in (a) and a SynAcrVF-3-56 residue in (b). Yellow dashed lines indicate polar contacts and black dashed lines indicate hydrophobic interactions.

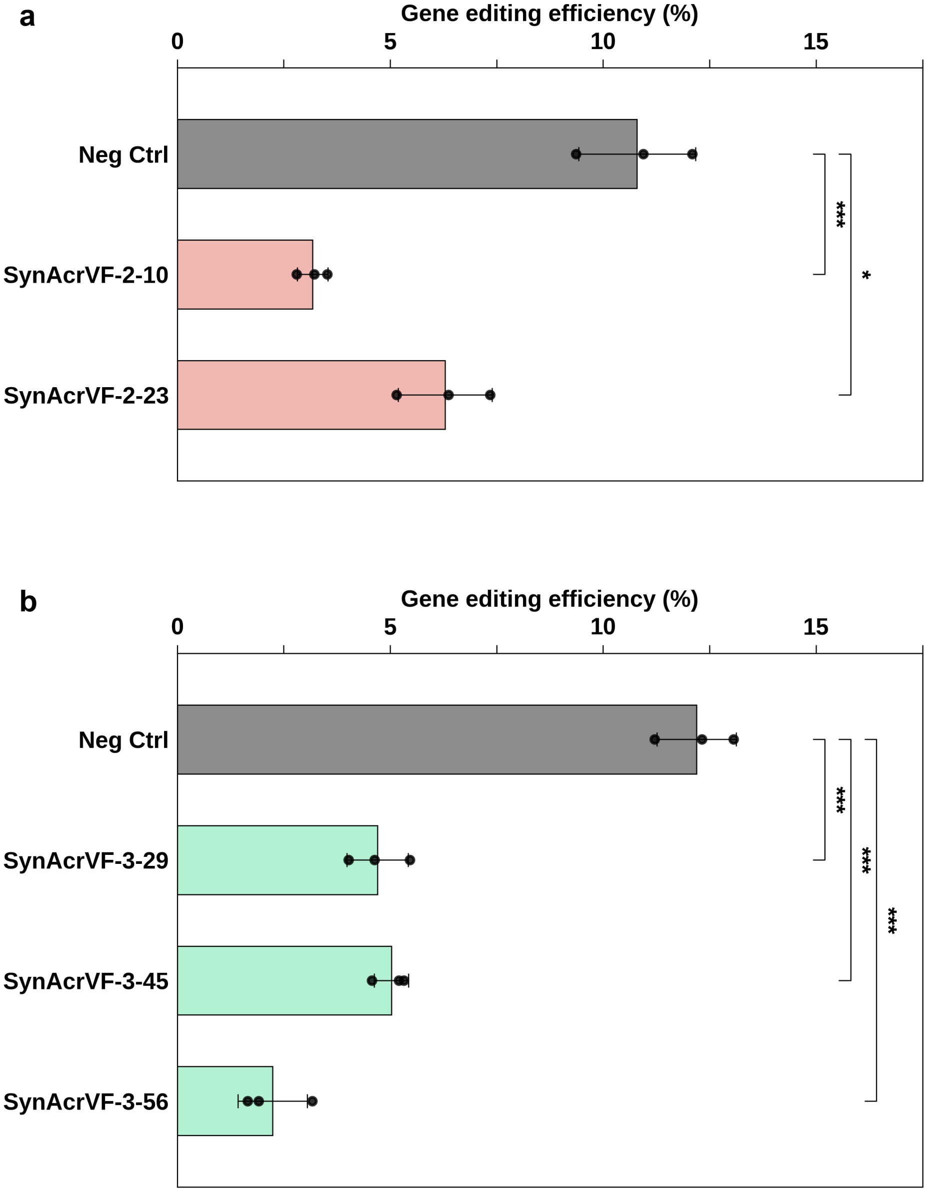


**Supplementary Figure 16: Effects of SynAcrs on Cas12f-mediated gene editing in mammalian cells.** Gene editing efficiency was measured as the percentage of gated singlets that were mCherry-negative in HEK293T *AAVS1*::*mCherry* cells. (a) enRhCas12f tested with SynAcrVF-2-10 and SynAcrVF-2-23. (b) epPsaCas12f tested with SynAcrVF-3-29, SynAcrVF-3-45, and SynAcrVF-3-56. Each SynAcr was compared with the empty vector control (Neg Ctrl) in the same panel. SynAcrVF-2-10 and SynAcrVF-2-23 reduced editing 3.4-fold and 1.7-fold, respectively; SynAcrVF-3-29, SynAcrVF-3-45, and SynAcrVF-3-56 reduced editing 2.6-fold, 2.4-fold, and 5.4-fold, respectively. Each point represents one independent transfection ($n = 3$). Bars show means $\pm$ s.d. Comparisons used two-tailed unpaired $t$-tests on untransformed percentages, as in **Fig. 1g**. *$P < 0.05$; ***$P < 0.001$.

### Supplementary Tables

| Name | Target | Direction | Sequence (5’ to 3’) |
| --- | --- | --- | --- |
| **Bacterial plasmid interference assay (pooled amplicon sequencing)** | | | |
| pTarget-Seq-FW | pTarget | Forward | CGCTCACAATTCTCGAGTCCCTATC |
| pTarget-Seq-RV | pTarget | Reverse | CAACTCAGCTTCCTTTCGGGCTTTG |
| **PCR amplification of the 3-kb linear DNA substrate** | | | |
| Substrate_FW | Linear DNA | Forward | CGCTCAGAAGAACTCGTCAAGAA |
| Substrate_RV | Linear DNA | Reverse | CTCACTGACTCGCTGCGCTCGGTC |
| **qPCR quantification of intact substrate after IVTT cleavage** | | | |
| Cas12f-qPCR-FW | Linear DNA | Forward | TGCTGTTCCGCTGGGCATGC |
| Cas12f-qPCR-RV | Linear DNA | Reverse | GCTCTCAAGGGCATCGGTCGAC |

**Supplementary Table 1: DNA oligonucleotides used in this study.** The pooled selection primers amplified the designed insert from recovered pTarget plasmids for nanopore sequencing. Substrate_FW and Substrate_RV were used to generate the 3-kb linear DNA substrate by PCR. The same qPCR primer pair was used for all three Cas12f orthologs to quantify the remaining intact substrate by amplifying a region spanning the cleavage site.

| Target | Designed Binder | Sequence | $\Delta$SASA target ($Å^2$) | Pairwise ipTM | ipSAE |
| --- | --- | --- | --- | --- | --- |
| AsCas12f (1–210) | SynAcrVF-1-13 | MSMDEEAEKAVEEALEAWREWLRKQGFPEE<br>EVEERTEWKREFYEFLLEKGKEDERVRESLIIH<br>SKNVVKWAKGESIR | 1160.5 | 0.93 | 0.83 |
| | SynAcrVF-1-13 | *Same as above* | 2252.9 | 0.94 | 0.86 |
| | AS2B-58 | ARAAQAAALDDLELEVEIAIQEKEDATLEKYYN<br>ALVKEGVPHDEAFKKADELADKDLAEWREKV<br>NAKVKEIRTAFENGDLDTAIAAAKELAELIPSLK<br>AAADALIDTIKA | | 0.91 | 0.81 |
| | SynAcrVF-1-13 | *Same as above* | 2170.6 | 0.94 | 0.84 |
| | AS2B-69 | SELEEKLEELDLEALGAYIFGDYEEAIKALTERI<br>ELDPNDVEAVRSLVRVSAELLEEKGRTEEAEK<br>LLKEGRKLIEEGKLEEAAKLALETAK | | 0.90 | 0.76 |
| RhCas12f (1–195) | SynAcrVF-2-10 | MADPKLTGSEMWDLAQEALHKVREEAEKRKL<br>KDPGEVQAKFAKKIMLLFMNYKGSNGPTKSEL<br>KKKLEEWKKEVLE | 860.3 | 0.89 | 0.71 |
| | SynAcrVF-2-10 | *Same as above* | 1297.6 | 0.96 | 0.87 |
| | RH2B-42 | KAKELVQKALDKAREAAILANAESKDKEIAKKIS<br>MEVTAASLALREGNLKEAIEYIEKASKLAKEGV<br>KEGKLPEEVGKLAKEAEKLAKEAKKEL | | 0.90 | 0.75 |
| | SynAcrVF-2-23 | MSEKEEFEKKLREETMKKIIELSKEHSDKVIEA<br>NEEYEKIIEETGDEKKAEEEMEKRMKEIEEEIS<br>KKAREIVEEEKKKFEEKFPK | 1114.1 | 0.90 | 0.73 |
| epPsaCas12f (349–586) | SynAcrVF-3-29 | MLSTSELREKVKDYYEGKIKDIEEIKSLLEKISN<br>EETREHFKEFVEMIDEIEEWKGDPEREDMIKIV<br>TELFIIILEILDDAEK | 1252.6 | 0.92 | 0.75 |
| | SynAcrVF-3-45 | MSPAERYAEEVLDPNSSYQPTYDEILVIMEIEY<br>KAVEIAPVTGGDEKEDDELIWKVSVKAFALFIE<br>KLFKAHGYEEVPEDPSPILRELLTDENKETIEK<br>VLKEVLEKLPEILEEVKKELE | 1261.0 | 0.84 | 0.59 |
| | SynAcrVF-3-56 | MSMLEEMKEWYESMSEEEQEEWLKELINISV<br>WWMRKVEHYFGKDEETFNEFLKNNDEPERE<br>FFEFTKAVYEKYKEINGEEATGVDAEIKVTEEL<br>LEFAKELIM | 1372.9 | 0.84 | 0.62 |

**Supplementary Table 2: Predicted interfaces of SynAcr–Cas12f complexes.** $\Delta\text{SASA}_{\text{target}}$ ($Å^2$) is the solvent-accessible surface area buried on Cas12f upon complex formation, calculated using the Shrake–Rupley algorithm with a 1.40 Å probe radius and 960 points per heavy atom. For ternary complexes, a single value gives the area buried on Cas12f by both binders together. All models were generated with AlphaFold3, except for the RhCas12f–SynAcrVF-2-10–RH2B-42 complex, which was modeled with a staged RoseTTAFold3 protocol [7]. For AlphaFold3 models, pairwise ipTM values were taken from the model output. For the RoseTTAFold3 model, pairwise ipTM values were estimated from the model’s predicted aligned error (PAE) matrix as described [5]. Applied to the AlphaFold3 models in this table, this calculation reproduces the AlphaFold3-reported pairwise ipTM with a mean absolute deviation of 0.008 (maximum 0.04). ipSAE was calculated as described [5], using 10 Å cutoffs for both PAE and interresidue distance.

| **Data collection and processing** | **AsCas12f–SynAcrVF-1-13** |
| --- | --- |
| Magnification | 150,000$\times$ |
| Voltage (kV) | 200 |
| Electron exposure ($e^-/Å^2$) | 49 |
| Defocus range ($\mu$m) | $-1.5$ to $-2.5$ |
| Pixel size (Å) | 0.933 |
| Symmetry imposed | C1 |
| Initial number of particles | 1,686,147 |
| Final number of particles | 184,554 |
| Map resolution (Å) | 6.56 |
| FSC threshold | 0.143 |
| Map resolution range (Å) | 4.8–15.6 |
| Initial model used (PDB code) | 8J12 |
| Fitting method | Rigid body |
| EMDB accession | EMD-90372 |

**Supplementary Table 3: Cryo-EM data collection, refinement and validation statistics.** Statistics are for the AsCas12f–SynAcrVF-1-13 complex. The AsCas12f REC domain (PDB 8J12) and the AlphaFold3 model of the complex were fitted into the map as rigid bodies; no atomic coordinates were refined against the map and no model was deposited, so the refinement, model-composition, *B*-factor, r.m.s.-deviation and validation statistics of the standard table are not applicable. The map resolution range is the directional range over 3,072 conical FSCs at the 0.143 threshold (conical FSC area ratio 0.08; Supplementary Figure 3); local resolution was not estimated.

### Supplementary References


1. Pacesa, M. *et al.* One-shot design of functional protein binders with BindCraft. *Nature* **646,** 483–492 (2025).
2. Butcher, J. *et al.* Atomic functional site scaffolding in biopolymers with RFdiffusion3. *Science* **394,** eaeh2982 (2026).
3. Dong, D. *et al.* Structural basis of CRISPR-SpyCas9 inhibition by an anti-CRISPR protein. *Nature* **546,** 436–439 (2017).
4. Marino, N. D. *et al.* Discovery of widespread type I and type V CRISPR-Cas inhibitors. *Science* **362,** 240–242 (2018).
5. Dunbrack, R. L. Rēs ipSAE loquuntur: What’s wrong with AlphaFold’s ipTM score and how to fix it. *bioRxiv.* Preprint. https://doi.org/10.1101/2025.02.10.637595 (Feb. 2025).
6. Salentin, S., Schreiber, S., Haupt, V. J., Adasme, M. F. & Schroeder, M. PLIP: fully automated protein-ligand interaction profiler. *Nucleic Acids Res.* **43,** W443–W447 (2015).
7. Corley, N. *et al.* Accelerating biomolecular modeling with AtomWorks and RF3. *bioRxiv.* Preprint. https://doi.org/10.1101/2025.08.14.670328 (2025).
